# Insights into the virome of the oriental rat flea *Xenopsylla cheopis*, the primary vector of the plague agent *Yersinia pestis*

**DOI:** 10.64898/2026.12.04.771338

**Authors:** Nicolas Bejerman, Humberto Debat

## Abstract

The oriental rat flea *Xenopsylla cheopis* is the principal vector of *Yersinia pestis*, however its virome is undescribed for the species. We re-analysed an RNA-seq library prepared from *X. cheopis* collected off the Oriental house rat *Rattus tanezumi* in Yunnan, China, which led to the identification of ten RNA viruses, a chaq-like RNA and one endogenous viral element. The RNA viruses comprise five picorna-like viruses, a virga-like virus, a chuvi-like virus, a bunya-like virus, two orthomyxo-like viruses and a galbut-like partitivirus. The closest relatives of four of these viruses were themselves recovered from fleas in Australia, Europe and China, and none shows affinity with vertebrate-infecting lineages. Virus-derived sequence from three lineages occurs in the *X. cheopis* genome, which to our knowledge is the first paleovirological survey reported for the Siphonaptera. This work provides the first glimpse of the *Xenopsylla cheopis* virome, revealing a distinct, actively replicating insect-specific viral community in the principal plague vector.

## Introduction

The oriental rat flea *Xenopsylla cheopis* (Rothschild) transmits *Yersinia pestis*, the agent of plague, and has carried that bacterium through the pandemics that shaped much of human demographic history. Transmission proceeds by two regurgitation-based routes, an early-phase mechanism operating within one to four days of an infectious blood meal and a delayed mechanism that depends on formation of a bacterial biofilm obstructing the flea proventriculus [1,2]. Comparative work on other flea species has shown that feeding behaviour, rather than any intrinsic refractoriness, governs whether the proventricular route can operate, and that *X. cheopis* represents the efficient extreme of that spectrum [1]. The species therefore remains a subject of sustained research into transmission, insecticide resistance and surveillance in extant plague foci. The viruses it carries have attracted far less attention.

Application of metatranscriptomics to invertebrates at scale showed the eukaryotic RNA virosphere to be both very large and largely unconnected to disease. Surveys of arthropod and other invertebrate transcriptomes expanded known RNA virus diversity by orders of magnitude, recovered the ancestry of the negative-sense RNA viruses from invertebrate hosts, and reshaped the phylogenies of most RNA virus families [3–5]. Within that expansion, haematophagous arthropods have been examined unevenly. Mosquitoes, ticks and sandflies have been surveyed repeatedly; fleas have not.

The flea virome literature remains small and recent. The first survey at virome scale examined 52 native Australian fleas and reported eighteen RNA viruses across nine viral families, 72% of them with positive-sense genomes, and found several falling in the same phylogenetic groups as viruses of ticks collected at the same sites, though none was associated with mammalian infection [6]. A comparative study of wild rabbits and their ectoparasites identified fifty novel viruses and showed that rabbits and their fleas and flies carry markedly distinct viromes, with viral contigs from shared families clustering in separate host-dependent lineages; no complete genome of a vertebrate-associated virus was recovered from any ectoparasite [7]. Most recently, ticks and fleas infesting *Marmota himalayana* on the Qinghai-Tibet plateau, where marmots are the plague reservoir, yielded thirty RNA viruses, nineteen of them from the flea *Oropsylla silantiewi*, and six viruses were nearly identical between ticks and fleas at 96.0 to 99.8% polymerase identity while reaching only 38.5 to 73.8% identity to previously known viruses [8]. A separate line of work established that the trypanosomatid parasites of fleas carry their own viruses, including narnaviruses, leishbunyaviruses and leishmaniaviruses, so a virus-like sequence recovered from a flea is not necessarily a virus of the flea [9].

No virome has been reported for *X. cheopis*. The gap is conspicuous: the species is the vector of greatest epidemiological consequence in its order, it is globally distributed with its commensal rodent hosts, and public sequence archives already contain transcriptomic data from it. Systematic mining of those archives has become a productive route to virus discovery in its own right, having expanded the number of known RNA virus species by roughly an order of magnitude from data already deposited [10].

Whether archived transcriptomic data can support virus discovery in an ectoparasite depends on questions that sequence similarity alone does not settle. Contigs assembled from a pooled, whole-body, polyadenylation-selected library may derive from viruses replicating in flea tissue, from the blood meal, from gut microbiota or eukaryotic parasites, or from virus-derived sequence integrated into the flea genome and transcribed as host RNA. Each alternative leaves a distinct signature in read coverage, in genome composition and in comparison with the host genome. Testing the last of these requires a host assembly, and flea genomes present a particular complication: the chromosome-level assembly of the cat flea *Ctenocephalides felis* revealed gene duplication affecting roughly 38% of protein-coding genes, more than 4,000 tRNA genes, and genome sizes varying between 433 and 551 Mb among individuals, with comparably broad estimates obtained for *X. cheopis*, suggesting that extensive copy-number variation is a trait of the order [11]. Multi-copy virus-derived sequence in such a genome will be collapsed or fragmented by assemblers, and its abundance in transcriptomic data will be inflated by multiply mapping reads.

Here we re-analyse a single publicly archived RNA-seq library prepared from *X. cheopis* collected from *R. tanezumi* in Lushui County, Yunnan, in July 2015, the province in which the third plague pandemic began. We reconstruct and annotate the viral sequences it contains, quantify each against the original reads, test their architecture against protein domain models and predicted structures, place them phylogenetically, measure intra-host variation, search for subviral agents, and screen every sequence against the *X. cheopis* genome assembly released in 2025. The analysis describes the virome of the principal plague vector, reassigns one sequence previously treated as viral to the flea genome, and identifies a capsid-encoding RNA whose polymerase source remains unresolved.

## Results

### Composition and abundance of the Xenopsylla cheopis virome

Twenty assembled scaffolds, totalling 87.9 kb, resolve into ten exogenous RNA viruses, one unassigned single-stranded RNA and one endogenous viral element. The viruses span the principal genome classes: four monopartite positive-sense genomes, one further positive-sense genome with a downstream coat protein gene, four segmented negative-sense genomes and one bisegmented double-stranded genome (Table 1; Figure 1). Of the 65,164,960 reads in this 32,582,480-pair library, 42,153 map to viral sequence, so the virome accounts for 0.065% of the sequenced reads (Tables S1, S4).

**Figure 1.**
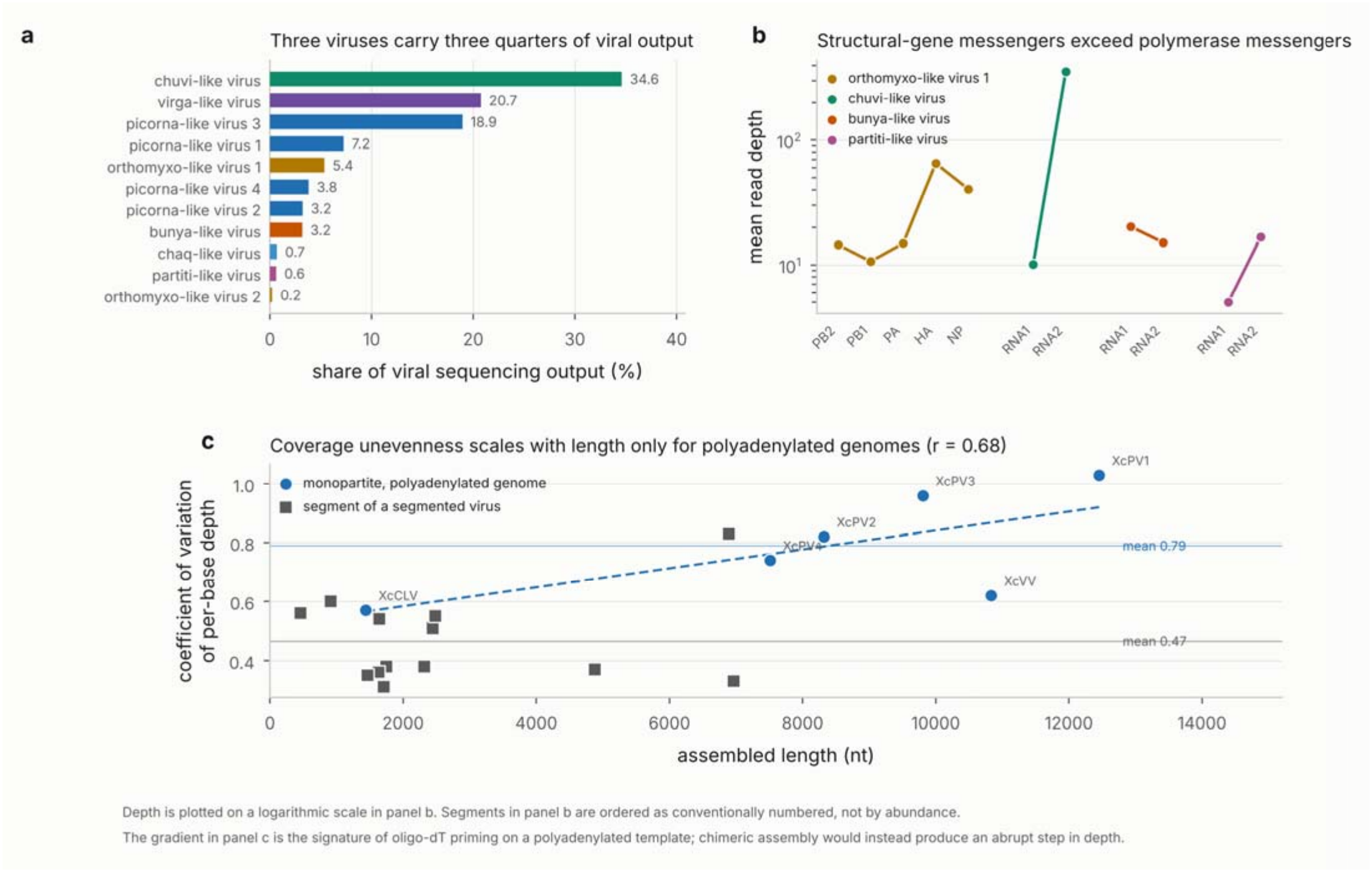
Composition, transcriptional architecture and coverage behaviour of the *Xenopsylla cheopis* virome. (**a**) Share of the mapped viral read pool held by each virus, with the endogenous element excluded; the chuvi-like, virga-like and picorna-like virus 3 genomes together account for 74.3% of the plotted total. (**b**) Mean read depth of the individual segments of each segmented virus, plotted on a logarithmic scale and ordered as the segments are conventionally numbered. Structural-gene messengers exceed polymerase messengers in three of the four viruses, by 4- to 6-fold in orthomyxo-like virus 1 and 35-fold in the chuvi-like virus, the gradient expected of transcription from a replicating template; the bunya-like virus departs from it, its L segment exceeding its nucleoprotein segment 20.2-fold to 15.1-fold. Orthomyxo-like virus 2 is omitted because none of its segments reaches the depth required for the comparison. (**c**) Coefficient of variation of per-base depth against assembled length, separating monopartite polyadenylated genomes, in which unevenness rises with length (*r* = 0.68, dashed fit, mean 0.79), from the individually short messengers of the segmented viruses, in which it does not (mean 0.47). Source data in Tables S3, S4 and S6.

**Table 1.**
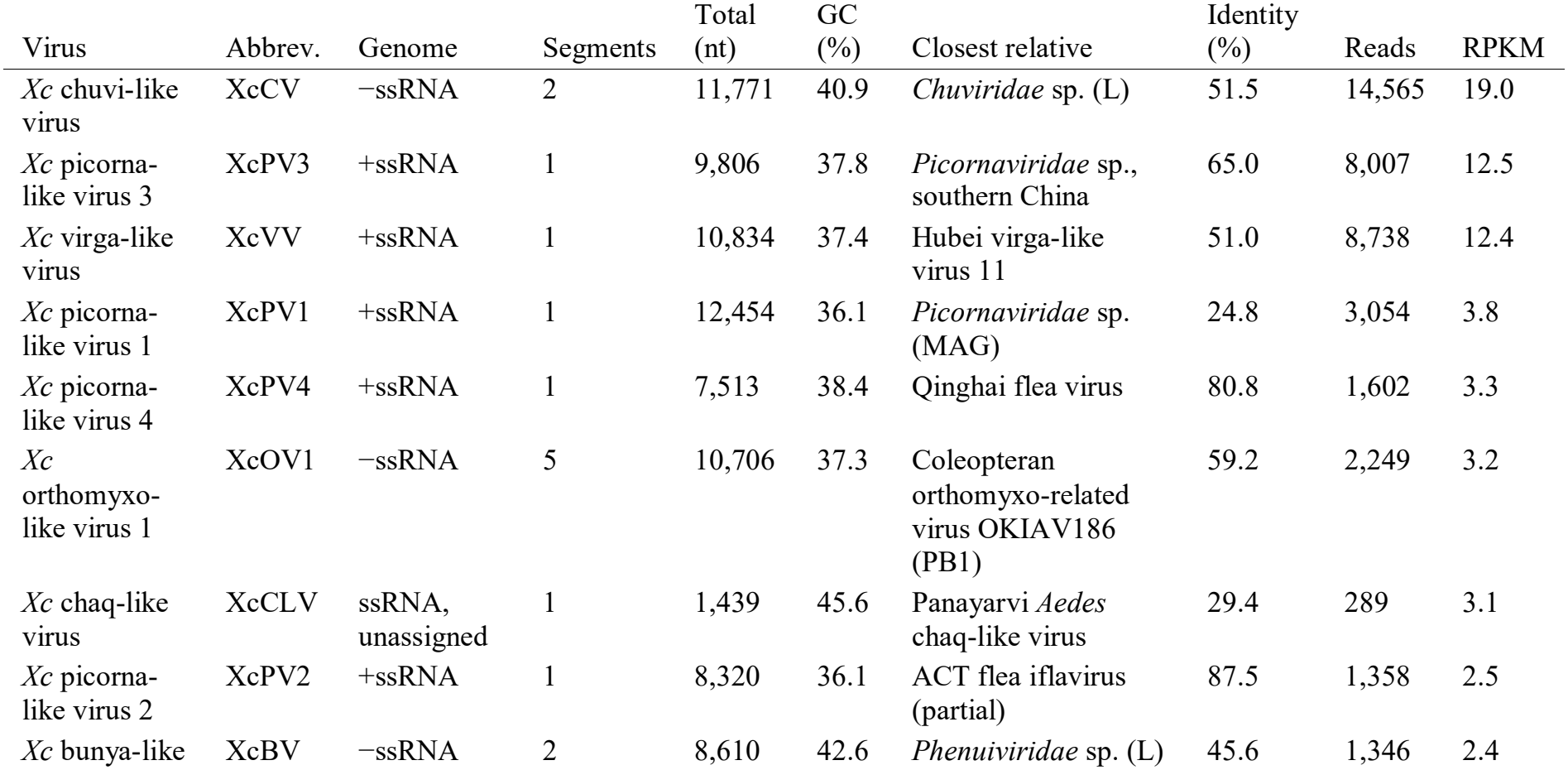
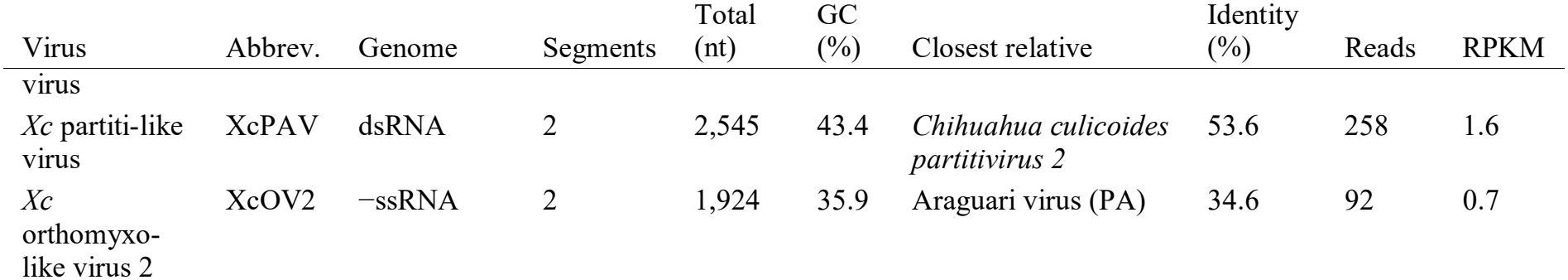
Viral sequences recovered from SRA run SRR2213661, with abundance and closest database relatives. Identity is to the highest-identity BLASTP match of the marker protein named in Table 2, which for picorna-like virus 2 is not its highest-scoring match. GC is the unweighted mean across segments for the segmented viruses. Reads and RPKM derive from mapping the complete library against the twenty scaffolds.

| Virus | Abbrev. | Genome | Segments | Total (nt) | GC (%) | Closest relative | Identity (%) | Reads | RPKM |
|---|---|---|---|---|---|---|---|---|---|
| *Xc* chuvi-like virus | XcCV | −ssRNA | 2 | 11,771 | 40.9 | *Chuviridae* sp. (L) | 51.5 | 14,565 | 19.0 |
| *Xc* picorna-like virus 3 | XcPV3 | +ssRNA | 1 | 9,806 | 37.8 | *Picornaviridae* sp., southern China | 65.0 | 8,007 | 12.5 |
| *Xc* virga-like virus | XcVV | +ssRNA | 1 | 10,834 | 37.4 | Hubei virga-like virus 11 | 51.0 | 8,738 | 12.4 |
| *Xc* picorna-like virus 1 | XcPV1 | +ssRNA | 1 | 12,454 | 36.1 | *Picornaviridae* sp. (MAG) | 24.8 | 3,054 | 3.8 |
| *Xc* picorna-like virus 4 | XcPV4 | +ssRNA | 1 | 7,513 | 38.4 | Qinghai flea virus | 80.8 | 1,602 | 3.3 |
| *Xc* orthomyxo-like virus 1 | XcOV1 | −ssRNA | 5 | 10,706 | 37.3 | Coleopteran orthomyxo-related virus OKIAV186 (PB1) | 59.2 | 2,249 | 3.2 |
| *Xc* chaq-like virus | XcCLV | ssRNA, unassigned | 1 | 1,439 | 45.6 | Panayarvi *Aedes* chaq-like virus | 29.4 | 289 | 3.1 |
| *Xc* picorna-like virus 2 | XcPV2 | +ssRNA | 1 | 8,320 | 36.1 | ACT flea iflavirus (partial) | 87.5 | 1,358 | 2.5 |
| *Xc* bunya-like | XcBV | −ssRNA | 2 | 8,610 | 42.6 | *Phenuiviridae* sp. (L) | 45.6 | 1,346 | 2.4 |
| Virus | Abbrev. | Genome | Segments | Total (nt) | GC (%) | Closest relative | Identity (%) | Reads | RPKM |
| virus |  |  |  |  |  |  |  |  |  |
| *Xc* partiti-like virus | XcPAV | dsRNA | 2 | 2,545 | 43.4 | *Chihuahua culicoides partitivirus 2* | 53.6 | 258 | 1.6 |
| *Xc* orthomyxo-like virus 2 | XcOV2 | −ssRNA | 2 | 1,924 | 35.9 | Araguari virus (PA) | 34.6 | 92 | 0.7 |

Every scaffold is covered across 100% of its assembled length, at mean depths between 3.3 and 356 reads. No sequence rests on a sparsely supported assembly, and no gaps interrupt any coding region (Table S3).

Abundance spans a 27-fold range (Figure 1a). The chuvi-like virus dominates at 19.0 RPKM, driven by its glycoprotein and nucleoprotein segment at 356-fold mean depth, followed by picorna-like virus 3 and the virga-like virus, each near 12.5 RPKM. Orthomyxo-like virus 2 sits at the other extreme, represented by only 92 reads across two segments, and is the least securely established member of the set: it was recovered as a glycoprotein and a partial PA, its best relatives reach 34.6% identity, and neither its polymerase nor its nucleoprotein was present in the original assembly.

Coverage is uniform for most sequences but becomes progressively less even with genome length among the monopartite positive-sense viruses, where depth rises from the 5′ to the 3′ end, 13.5-fold between the first and last deciles of the 12.5 kb XcPV1 genome. The coefficient of variation of per-base depth averages 0.79 across those genomes, against 0.47 for the segmented viruses whose messenger RNAs are individually short (Figure 1c). Unevenness also rises with length among them, though with six sequences the trend is not significant (*r* = 0.68, *n* = 6, *p* = 0.14) and we report it as a description of the set rather than as a tested relationship; the twenty-fold span of depth within picorna-like virus 1 alone makes the same point without it. This gradient is the signature of oligo-dT-primed library preparation acting on polyadenylated templates. Chimeric assembly would instead produce an abrupt discontinuity in depth at the junction, and no such discontinuity occurs at any position in any scaffold.

### Genome organisation and conserved protein modules

All twenty-six coding regions mapped to their scaffolds lie on the plus strand, and twenty-two of them begin with an initiation codon and end in a termination codon (Table S2). The exceptions are products truncated by the end of their contig, among them the polymerase PA of orthomyxo-like virus 2, whose coding region was called *de novo*: the longest reading frame on that 456 nt scaffold occupies nt 3 to 431 on the plus strand, encodes the 143 residues used in the phylogeny below, and terminates in frame at nt 432, so the fragment is complete at its 3′ end and truncated at its 5′ end by the contig boundary. Domain assignment resolves most of the proteins annotated as hypothetical in the original analysis and in several cases fixes their identity against the architecture expected for the lineage (Figure 2; Table S16).

**Figure 2.**
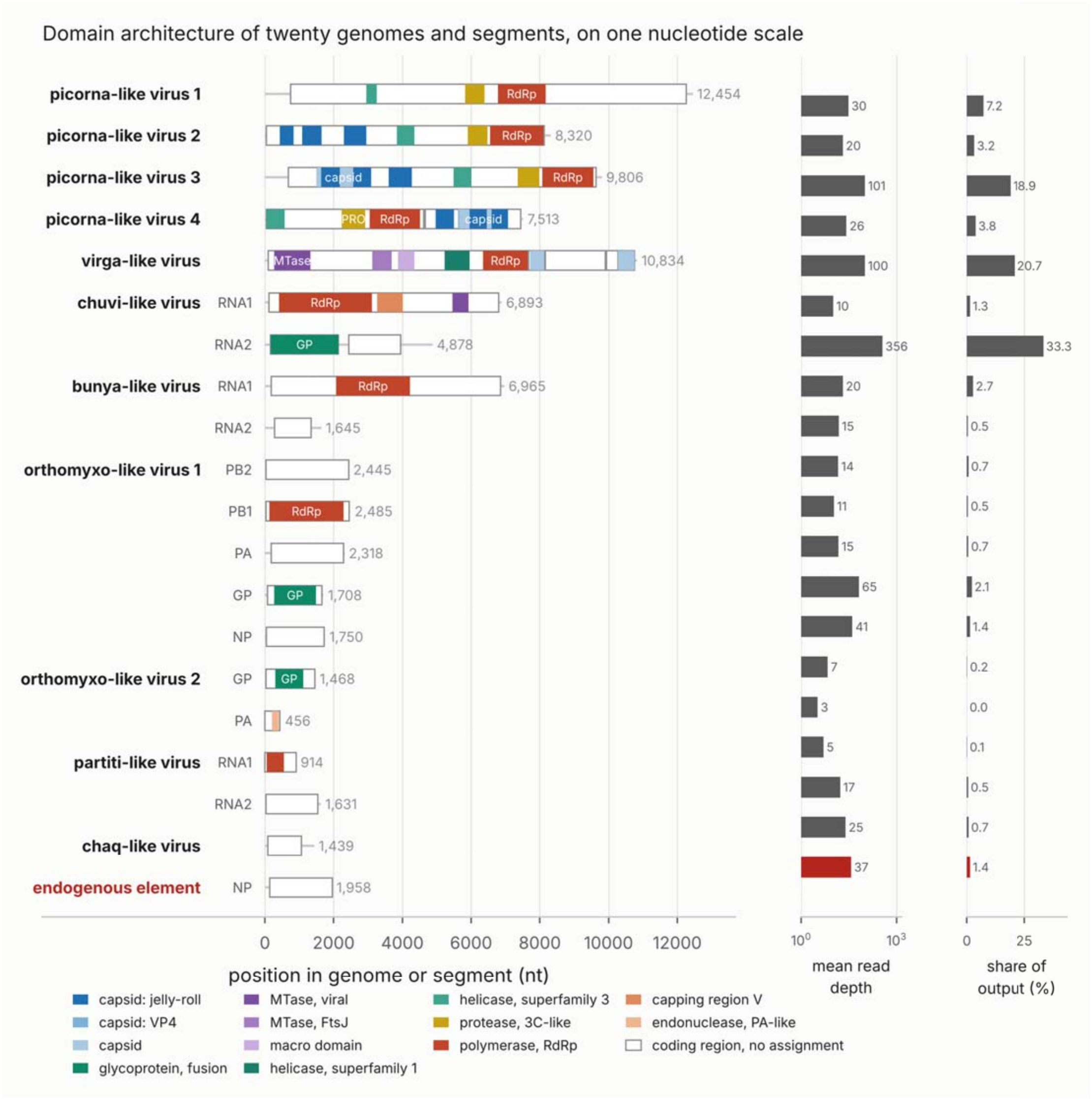
Genome organisation and domain architecture of the recovered viruses. Every scaffold is drawn to one nucleotide scale. The thin line is the assembled sequence, the outlined box the coding region, and the filled blocks the functional domains recovered by InterProScan, mapped from amino acid into nucleotide coordinates; stretches of coding sequence carrying no domain assignment therefore appear as gaps within the outline. The virga-like virus carries the complete alphavirus-like replicative module (viral methyltransferase, FtsJ-class methyltransferase, macro domain, superfamily-1 helicase and polymerase) followed by two small coat protein genes, each carrying a tobamovirus-like signature. Picorna-like virus 4 shows dicistrovirus organisation, with the non-structural polyprotein preceding the capsid polyprotein, against the single open reading frame with amino-terminal capsid domains seen in picorna-like viruses 2 and 3. Picorna-like virus 1 carries no detectable capsid domain, and its amino-terminal 733 and carboxy-terminal 1,368 residues are both unassigned. The polymerase PA segment of orthomyxo-like virus 2 carries a coding region called *de novo* and retains the influenza PA signature despite the segment being truncated by the contig end. The right-hand columns give mean read depth on a logarithmic scale and share of viral output; the endogenous element is shown in red. Source data in Tables S1, S2, S4 and S16.

### Positive-sense genomes

The four picorna-like viruses adopt two architectures. XcPV4 is a *bona fide* dicistrovirus [12]: a non-structural polyprotein carrying a superfamily-3 helicase (residues 26 to 141), a chymotrypsin-like protease matching both a tungro spherical virus peptidase profile and the trypsin-like serine protease superfamily (733 to 958), and a polymerase matching the *Dicistroviridae* RdRp model across residues 1,164 to 1,483; and, downstream of an intergenic region, a separate structural polyprotein with three jelly-roll capsid domains and a cricket paralysis virus VP4 domain. XcPV2 and XcPV3 carry the opposite arrangement within a single open reading frame, with capsid jelly-rolls amino-terminal and helicase, protease and polymerase carboxy-terminal, as in iflaviruses [13]. XcPV1 departs from both: across 3,837 residues only a weak helicase signal (734 to 836), a 3C-like protease (1,694 to 1,882) and the polymerase core (2,011 to 2,474) are detectable. No capsid domain is detectable anywhere in the polyprotein, and its amino-terminal 733 residues, the position capsids occupy in XcPV2 and XcPV3, return nothing from a maximum-sensitivity profile search beyond a 22% match to another hypothetical protein (Figure S1).

The intergenic region of XcPV4 is 233 nt and contains a complete internal ribosome entry site, which places the capsid initiation codon 63 codons downstream of the position recorded in the original annotation. The annotated intergenic region measured 44 nt, where dicistrovirid intergenic internal ribosome entry sites occupy roughly 190 nt [14], and an in-frame termination codon eight codons upstream of the recorded start made the reading frame too short to accommodate one. The cripavirus IGR-IRES model is present over its full 196 positions (Rfam RF00458, nt 4,593 to 4,768, *E* = 4.2 × 10 ) and spans the annotated boundary. Dicistrovirid IGR-IRESs assemble 80S ribosomes directly and initiate translation at a non-AUG codon immediately 3′ of the element [14], so the recorded AUG cannot be the initiation site. Homology gives the same position: the capsid polyprotein of Qinghai flea virus, the closest relative, aligns to our sequence from residue 64, and the protein beginning at that residue is 862 residues long, the length of the Qinghai capsid, and aligns to it over its full length without gaps. The initiation codon is the AUG at nt 4,855, the functional intergenic region is 233 nt, and the IRES lies within it (Figure S2; Tables S45, S46). Capsid identity to Qinghai flea virus is 80.8% for the annotated protein and 80.5% for the corrected one, so the taxonomic reading is unchanged by the correction.

The virga-like virus carries the complete replicative module of the alphavirus-like supergroup within a single 2,542-residue protein: an amino-terminal viral methyltransferase (59 to 412), a second, FtsJ-class methyltransferase with a vaccinia VP39 fold (1,013 to 1,195), a macro domain (1,274 to 1,403), a superfamily-1 helicase (1,713 to 1,954) and the polymerase (2,087 to 2,521), which matches the kitavirid RdRp model at *E* = 8.1 × 10 □¹ □¹. Two downstream open reading frames, of 152 and 160 residues, each carry a tobamovirus-like coat protein signature, identifying as structural two products that previously carried no annotation (Tables S16, S50).

### Negative-sense and double-stranded genomes

The chuvi-like virus has the canonical bisegmented chuvirid layout [15,16], with the two genes of RNA2 separated by the intergenic junction given in Table S44. RNA1 encodes an L protein combining the mononegaviral polymerase domain (99 to 998) with the mRNA-capping region V (1,050 to 1,298); RNA2 carries two genes, a glycoprotein and a nucleoprotein, the latter identified by similarity to the putative nucleoprotein of Wenzhou crab virus 2. The glycoprotein has the topology of a membrane fusion protein, with a cleaved signal peptide at residues 1 to 25, a 525-residue ectodomain matching a viral fusion glycoprotein profile at *E* = 1.4 × 10□ ¹□□ , and a single transmembrane anchor at 551 to 573 (Table S14).

The bunya-like virus L protein carries the bunyaviral polymerase domain (630 to 1,347), the L-protein amino-terminal domain (91 to 245) and the PROSITE profile for polymerases of segmented negative-strand viruses.

The proteins we recorded as haemagglutinin in both XcOV1 and XcOV2 match the baculovirus gp64 envelope glycoprotein family rather than any influenza haemagglutinin model, each with a cleaved signal peptide and a single carboxy-terminal transmembrane anchor, XcOV1 at residues 500 to 517 and XcOV2 at 451 to 470. gp64-related envelope proteins are characteristic of thogotoviruses and quaranjaviruses, and the gp64-like protein of the quaranjavirus Wellfleet Bay virus has demonstrated membrane fusion activity [17]. This assignment agrees with the phylogenetic placement of both viruses, and these proteins are gp64-like envelope glycoproteins. The XcOV1 PB1 matches the influenza PB1 polymerase model across residues 33 to 752, and the 143-residue XcOV2 fragment matches the influenza PA model (PF00603) over residues 68 to 131, which places part of the endonuclease-bearing PA subunit within the recovered sequence.

### Polymerase catalytic motifs

Each polymerase carries the catalytic motif C variant expected for its genome class. Motif C was assigned by alignment position within each lineage rather than by scanning for the tripeptide, which also recovers spurious copies (Methods; Table S19). On that basis the bunya-like L protein carries SDD at residue 1,178 and the orthomyxo-like PB1 carries SDD at residue 487, each matching 51 of 51 references. The four picorna-like polymerases and the virga-like polymerase carry GDD, at residues 2,358, 2,547, 2,840, 1,364 and 2,395, matching 81 of 84 references.

The chuvi-like L protein carries GDD at residue 713, in the context LLCKGDDLR, as do all 51 chuvirid L proteins in the alignment. Chuvirids therefore use GDD at motif C, where Mononegavirales use GDN; the other four jingchuviral families are not represented in this alignment and the generalisation is not extended to them. In every case a motif A aspartate pair lies upstream in the same frame, and the superfamily-3 helicase Walker A motifs and the GxCG protease nucleophiles of the picorna-like viruses are intact (Figure S1; Table S18).

Two sequences lack the motif. The partiti-like RdRp is a 304-residue fragment, open at both ends, whose polymerase domain is detectable only over residues 18 to 184, and the catalytic motif lies beyond the assembled sequence. The chaq-like virus ORF1 contains no GDD, SDD or related triad anywhere in its 327 residues and returns no domain assignment of any kind, so it does not encode a polymerase.

### Phylogenetic placement

Twelve maximum-likelihood phylogenies were inferred from datasets assembled from current database relatives (Table S20); eleven are presented, the twelfth being a stricter-coverage version of the PA alignment. ModelFinder selected Q.pfam+F+I+G4 in eight cases, LG+I+G4 in two, and Q.pfam+G4 and Q.pfam+F+G4 in one each. Support is reported throughout as SH-aLRT / ultrafast bootstrap.

### Picornavirales

The four picorna-like viruses occupy four distinct positions within the order, each recovered with maximal support (Figure 3). XcPV4 falls inside the dicistrovirus radiation, sister to Qinghai flea virus (100/100), within a clade that also contains *Coccinevirus septempunctatae* and *Coccinevirus bipunctatae* and lies adjacent to Israeli acute paralysis virus and Kashmir bee virus. Its identity to Qinghai flea virus is 88.0% in the non-structural polyprotein and 80.8% in the capsid. No species demarcation criterion has been established for the *Dicistroviridae* [12], so the assignment rests on divergence and phylogenetic position rather than on a threshold. XcPV2 is sister to ACT flea iflavirus (100/100) at 87.5 to 88.3% identity, then to Watson virus (86/96) at 48.9%, within the iflavirus radiation. Both relatives were recovered from fleas in Australia [6]. One caveat constrains the taxonomy: the two ACT flea iflavirus records are partial polyproteins of 766 and 619 residues that align to XcPV2 residues 1,928 to 2,692, within the polymerase. Isolates of one iflavirus species share more than 90% capsid amino acid identity [13], and no capsid sequence exists for ACT flea iflavirus, so the criterion cannot be applied. The two viruses are closely related and probably congeneric; whether they are conspecific cannot be determined from available data. XcPV2 provides the first near-complete genome for this lineage. XcPV3 is sister (100/100) to an unclassified picornavirus recovered from small mammals in southern China, at 65.0% identity over its full length, and sits near *Hubei odonate virus 3*. XcPV1 branches deeply, outside all of the above. Its sister group comprises nine divergent invertebrate picorna-like viruses, among them *Hubei picorna-like virus 52*, *Wuhan house centipede virus 2*, *Diabrotica virgifera virgifera virus 3*, *Coccipicornavirus germanense* and *Hubei earwig virus 3*, at 24 to 32% identity, and the next clade outward is supported at 99.8/100. At that level of divergence, across a 12.5 kb genome whose carboxy-terminal third carries no detectable domain, XcPV1 represents a lineage with no close described relative and is the strongest candidate here for a taxon above the species rank.

**Figure 3.**
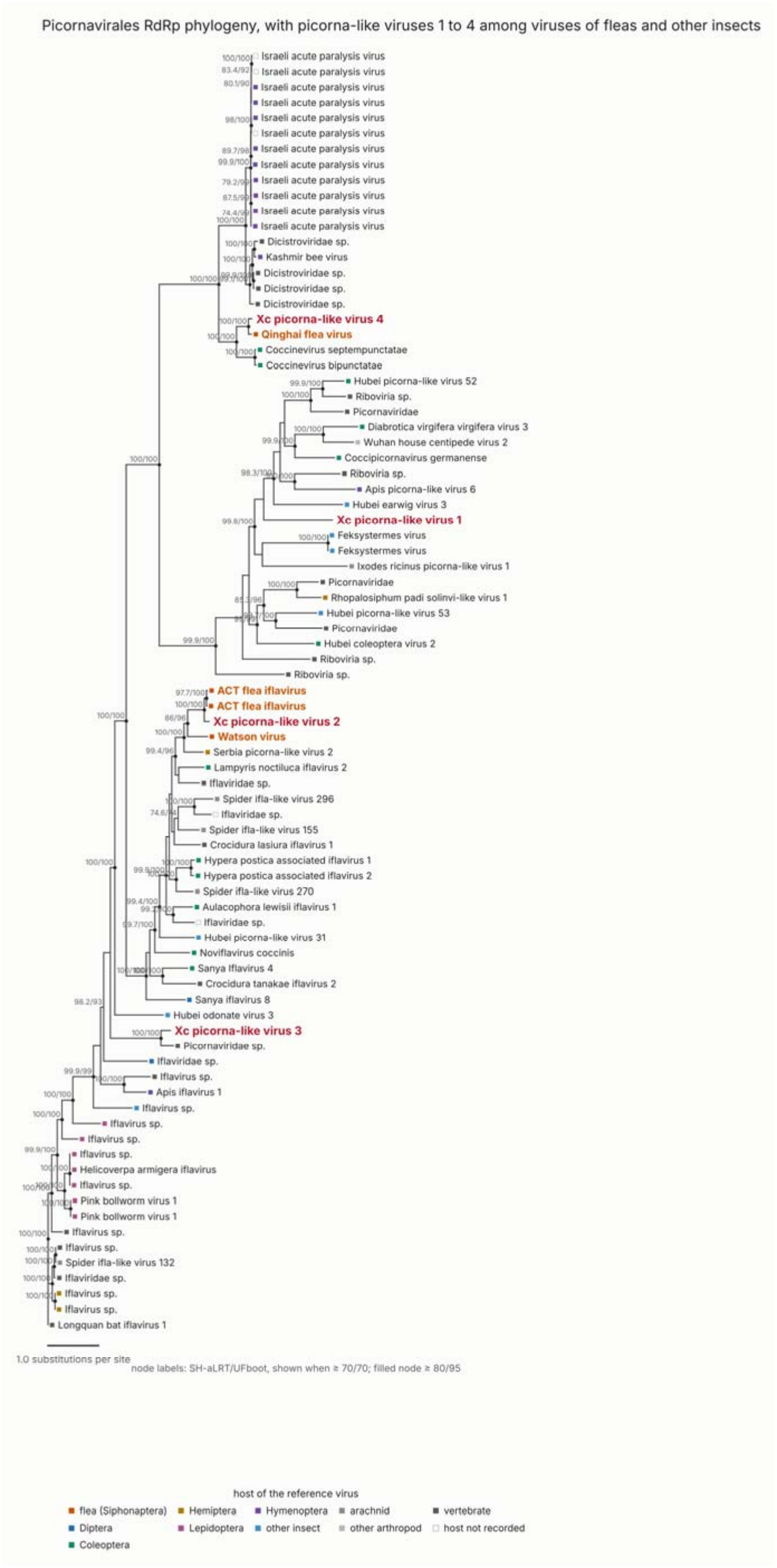
Maximum-likelihood phylogeny of *Picornavirales* RNA-dependent RNA polymerases. Inference from 83 sequences over 2,245 retained alignment columns under Q.pfam+F+I+G4. Filled nodes indicate SH-aLRT ≥ 80 and ultrafast bootstrap ≥ 95 from 1,000 replicates each; the scale bar is in substitutions per site. The four viruses described here are in red and tip labels carry the host group resolved from the GenBank source qualifiers of each reference through NCBI Taxonomy (Table S21). Picorna-like virus 4 falls within the dicistroviruses beside Qinghai flea virus, a virus of Chinese fleas; picorna-like virus 2 beside ACT flea iflavirus of Australian rabbit fleas, within the iflaviruses; picorna-like virus 3 beside an unclassified picornavirus of southern Chinese small mammals; and picorna-like virus 1 within a deep assemblage of divergent invertebrate picorna-like viruses with no close described relative.

### Negative-sense and double-stranded genomes

The chuvi-like virus L protein is sister to an unclassified *Chuviridae* sp. at 51.5% identity, then to a *Chuvivirus* at 49.5% (98.6/99) and *Spider chuvirus 5* at 43.6% (97.4/100) (Figure S3). Chuvirids of different species share less than 90% L-protein identity and those of different genera less than 31% [15], so XcCV represents a new species within an established genus-level grouping.

Both segments of the bunya-like virus place it congruently. In the L phylogeny XcBV is closest to Browner virus (43.5%) within a clade of invertebrate phenuivirus-related viruses supported at 98.5/99, which is in turn sister (100/100) to a group containing *Wuhan insect virus 16* and *Spider bunya-like virus 28* (Figure S4). Browner virus is also the best database match for the nucleoprotein, at 35.0% identity, though the nucleoprotein alignment is shorter and less resolved and places XcBV nearest to unclassified elliovirals and to sequences annotated from insect genome assemblies rather than beside Browner virus (Figure S5). Segment co-assignment therefore rests on the shared best match and on both segments falling within the same invertebrate phenuivirus-related radiation, not on congruent topology. It nonetheless resolves an apparent conflict in the best-hit annotations, in which the L protein returned *Phenuiviridae* labels and the nucleoprotein returned labels referring to *Elliovirales*. The two phylogenies place the virus consistently on the phenuivirid side; the discordant labels reflect provisional naming of metagenome-assembled references, under a classification of the negative-sense RNA viruses that has been substantially reorganised in recent annual updates [18].

Orthomyxo-like virus 1 is placed consistently by its two polymerase subunits, beside *Coleopteran orthomyxo-related virus OKIAV186* in PB1 (59.2%; clade 98.5/99) and in PA (46.1%; clade 99.6/100), among insect orthomyxo-like viruses (Figures S6, S7). Its nucleoprotein cannot be placed: that alignment is poorly resolved at 24 to 30% identity and the branch subtending XcOV1 carries 0.4/77, so no claim is made from that marker (Figure S8). Orthomyxo-like virus 2 is represented by the 143-residue PA fragment described above, retained in the alignment only after relaxing the coverage filter. It nevertheless resolves, falling within a clade supported at 97.9/86 that also contains Lestrade virus, recovered from *Pygiopsylla* fleas in Australia [6], and *Siphonapteran orthomyxo-related virus OKIAV157*, recovered from the European hen flea *Ceratophyllus gallinae* [5], which are sister to each other at 100/100. XcOV2 is not their immediate neighbour: its own subtending group, supported at 68.5/82, comprises dipteran and hemipteran orthomyxo-like viruses (Figure S7). Given the fragment length this placement is provisional, though its two closest relatives being flea viruses is consistent with the gp64-like glycoprotein architecture reported above.

The partiti-like RdRp falls within the arthropod partitivirus radiation, in a clade supported at 89.4/76 containing *Galbut virus* at 54.8 to 55.5% identity, *Hubei partiti-like virus 19*, *Hebron partiti-like virus* and *Soybean thrips partiti-like virus 10*, with *Chihuahua culicoides partitivirus 2* (53.6%) and *Hubei partiti-like virus 17* (52.2%) as nearest neighbours (Figure S9).

The chaq-like ORF1 groups with *Chaq virus-like 2* and *3* at 90.6/90 and with *Panayarvi Aedes chaq-like virus* at 97.3/98 (Figure S10). Its single nearest relative in the tree is a sequence annotated from the genome of the flea beetle *Psylliodes chrysocephalus* (27.2%), which indicates that chaq-like sequences are themselves subject to endogenisation.

### Co-occurrence of a galbut-like partitivirus and a chaq-like RNA

The joint presence of a galbut-like partitivirus and a chaq-like RNA in one library reproduces the pattern described in *Drosophila*, where chaq virus has been referred to as a probable satellite of galbut virus or as an optional additional galbut segment [19]. That association is now better documented and more equivocal than when first reported. In a survey of 957 wild flies that recovered 368 coding-complete or near-complete galbut and chaq sequences, chaq is still described as the likely satellite of galbut; it occurs in exclusive association with two of the three galbut clades and not the third; and it participates in reassortment with the galbut segments themselves, which is the behaviour of a facultative supernumerary segment rather than of an autonomous satellite [20].

The pairing is not confined to *Drosophila*. The closest relative of XcCLV is a chaq-like virus from *Aedes* (29.4%), ahead of *Drosophila* chaq virus itself (25 to 27%), and the closest relative of the XcPAV RNA2 product is a partiti-like virus deposited from the same study under an adjacent accession. Chaq-like and partiti-like sequences therefore co-occur in Drosophilidae, Culicidae and now Siphonaptera, three insect orders, in datasets generated by different groups. A recurrent phylogenetic association of this kind argues that the relationship is real without constraining its nature. The depths of the two sequences here are compatible with a dependent relationship, 24.8-fold for XcCLV against 5.0- and 16.8-fold for the XcPAV segments, though co-occurrence within a single pooled library cannot establish dependence. Two readings remain open: a facultative supernumerary segment of the partiti-like virus, or an autonomous capsid-encoding satellite virus. The structural evidence below excludes only the narrower possibility that XcCLV encodes a second capsid of the partitivirid type.

### Identity to closest relatives and species demarcation

Formal demarcation criteria exist for a minority of the lineages represented here, most of which fall in groups that ICTV has not classified below the family level, and the criteria that do exist are set out in the ICTV online Report chapters rather than in the summary taxonomy profiles. Of the four families relevant here, *Iflaviridae* and *Chuviridae* define species thresholds, *Partitiviridae* defines genus thresholds only, and *Dicistroviridae* has no formal species criteria. Where criteria exist we apply them; elsewhere we report identity to the closest relative and refrain from assigning rank (Table 2; Figure S13). We use the virus names given throughout and propose that each virus, with the exception of the incompletely characterised orthomyxo-like virus 2 and the unassigned chaq-like RNA, represents a tentative new species. Formal species names conforming to ICTV binomial nomenclature are not proposed here and would be the subject of separate taxonomic proposals.

**Table 2.** Identity to the closest relative and applicability of ICTV demarcation criteria.

| Virus | Closest relative | Marker | Identity (%) | Applicable criterion | Assessment |
|---|---|---|---|---|---|
| XcPV4 | Qinghai flea virus | capsid; non-structural | 80.8; 88.0 | no species criteria established for the family [12] | tentative new species |
| XcPV2 | ACT flea iflavirus | RdRp region | 87.5–88.3 | isolates of one species share > 90% capsid identity [13]; no capsid sequence exists for the relative | not applicable; closely related, probably congeneric |
| XcPV3 | *Picornaviridae* sp. (southern China) | polyprotein | 65.0 | none established | tentative new species |
| XcPV1 | *Hubei picorna-like virus 52* and relatives | RdRp | 24.8–31.8 | none established | divergent lineage; candidate for rank above species |
| XcVV | *Hubei virga-like virus 11* | replicase | 51.0 | none established | tentative new species |
| XcCV | *Chuviridae* sp. | L | 51.5 | viruses of different species share < 90% L identity and of different genera < 31% [15] | tentative new species within an established genus-level grouping |
| XcBV | Browner virus | L | 43.5 | none established for this group | tentative new species |
| XcOV1 | Coleopteran orthomyxo-related virus OKIAV186 | PB1 | 59.2 | none established | tentative new species |
| XcOV2 | Araguari virus | PA | 34.6 | none established | incompletely characterised orthomyxo-like virus; no species proposed |
| XcPAV | *Chihuahua culicoides partitivirus 2* | RdRp | 53.6 | genera demarcated at < 24% RdRp identity and by plant, fungal or protozoan host [21]; this virus lies outside the five classified genera | family criteria do not apply; tentative new species |
| XcCLV | Panayarvi *Aedes* chaq-like virus | ORF1 | 29.4 | none established | unassigned; capsid-encoding, polymerase-free |

### Predicted structures identify the envelope, nucleocapsid and capsid proteins

Fifteen proteins and protein assemblies were modelled with AlphaFold [22], searched against AFDB50 and PDB100 with Foldseek [23], and compared quantitatively by TM-align [24] against curated panels of capsid folds and of the three viral fusion-protein classes (Table 3; Tables S23 to S29). TM-score has no absolute meaning without a reference scale. All-against-all alignment of the reference set, including four proteins of unrelated fold, places unrelated pairs at TM 0.22 to 0.38, and this interval is the fold-negative floor against which every score below is read (Figure 4b; Table S25).

**Figure 4.**
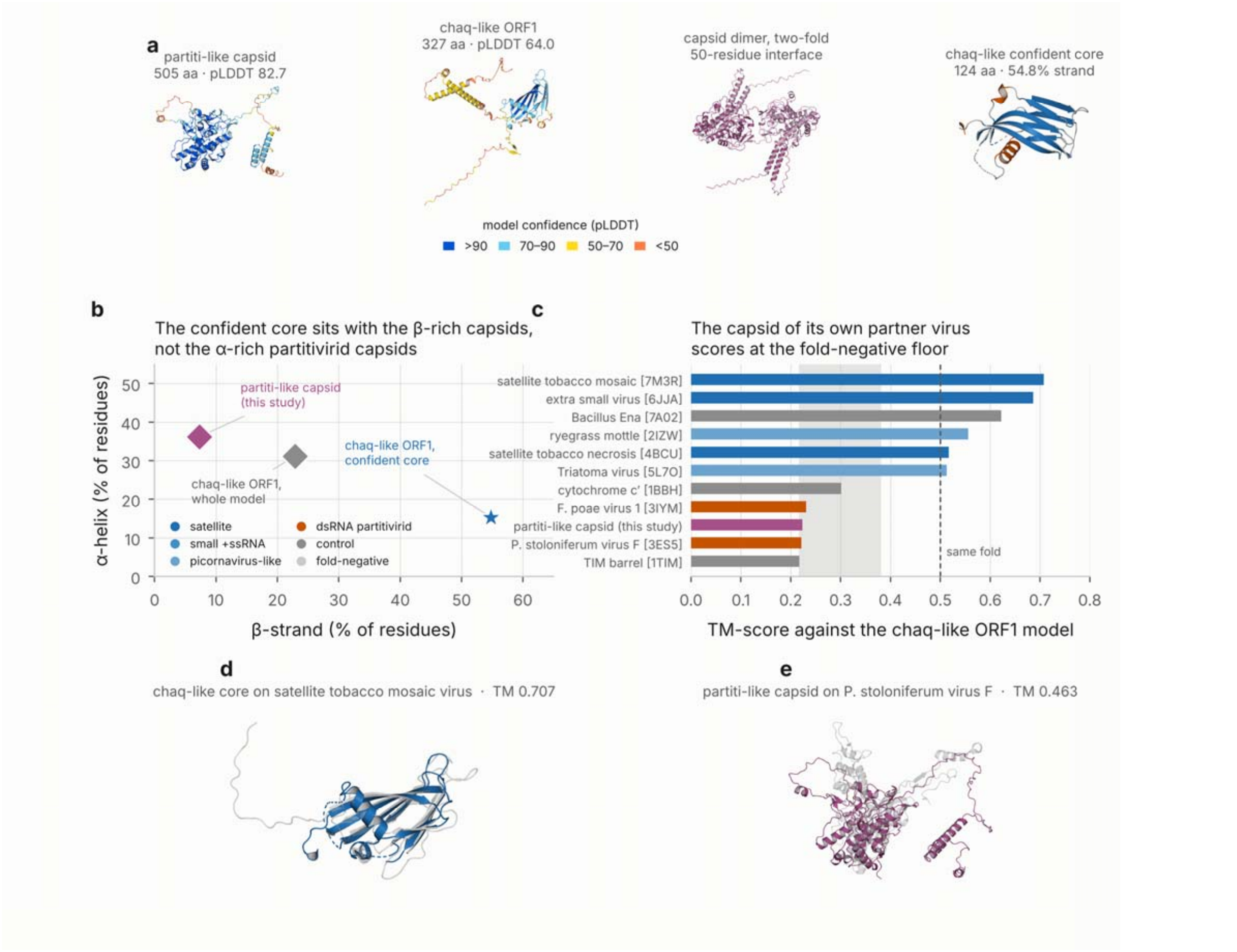
The chaq-like ORF1 product carries a jelly-roll capsid fold that differs from the partitivirid capsid encoded in the same library. (**a**) Ray-traced models, left to right: the partiti-like RNA2 capsid and the chaq-like ORF1 monomer, both coloured by AlphaFold confidence band (dark blue > 90, light blue 70 to 90, yellow 50 to 70, orange < 50); the two-fold partitivirid capsid dimer with its 50-residue interface; and the 124-residue confident core of the chaq-like protein coloured by secondary structure. (**b**) Secondary-structure composition of each model and reference, as the percentage of residues in β-strand against the percentage in α-helix. The confident core of the chaq-like protein falls among the β-rich capsids at 54.8% strand against 15.3% helix, while the partiti-like capsid is α-rich at 40.1% helix against 8.9% strand; measured over the whole chaq-like model the fractions are diluted to 22.9% and 31.2% by low-confidence coil. (**c**) TM-scores of every reference against the chaq-like ORF1 model, with the fold-negative floor of 0.22 to 0.38 shaded and the conventional same-fold threshold of 0.5 marked. Both partitivirid capsids, including the one encoded by the virus accompanying it in this library, score at the floor, while a bacterial jelly-roll of no viral relevance reaches 0.622, so the score cannot distinguish a satellite capsid from the capsid of an autonomous small RNA virus. (**d**) Superposition of the chaq-like confident core on satellite tobacco mosaic virus capsid protein (7M3R, grey) at TM 0.707. (**e**) Superposition of the partiti-like RNA2 capsid model on *Penicillium stoloniferum* virus F capsid protein (3ES5, grey) at TM 0.463. Source data in Tables S24 to S29.

**Table 3.** AlphaFold models, closest experimentally determined structures and fold assignments. pLDDT is the mean over Cα atoms. TM-scores are normalised by the shorter chain and are quoted where a single reference defines the assignment; entries marked with a dash were assigned from Foldseek matches to a consistent set of references, no single structure defining them.

| Protein | Assembly | pLDDT | Closest structure | TM | Assignment |
|---|---|---|---|---|---|
| XcBV nucleoprotein | monomer | 89.5 | Toscana, Granada, Rift Valley fever virus N | – | phlebovirus nucleoprotein fold |
| XcOV1 glycoprotein ectodomain | trimer | 85.7 | baculovirus gp64 (3DUZ) | 0.786 | gp64-like class III fusion protein |
| XcOV1 nucleoprotein | monomer | 85.6 | influenza D, B and A nucleoproteins | – | orthomyxovirus nucleoprotein fold |
| XcCV glycoprotein ectodomain | trimer | 83.6 | paramyxovirus F (2FXP) | 0.685 | class I fusion protein |
| XcPAV RNA2 capsid | monomer | 82.7 | *Penicillium stoloniferum* virus F CP (3ES5) | 0.463 | partitivirid capsid |
| XcDV NS1 | monomer | 76.7 | AAV2 Rep, papillomavirus E1 | – | superfamily-3 helicase, parvovirus initiator type |
| XcCV nucleoprotein | monomer | 75.3 | mumps, measles, Sendai, parainfluenza N | – | mononegaviral nucleoprotein fold |
| XcDV capsid | monomer | 71.3 | *Galleria mellonella* densovirus (1DNV) | – | densovirus capsid |
| XcCLV ORF1 | monomer | 64.0 | satellite tobacco mosaic virus CP (7M3R) | 0.707 | single jelly-roll capsid fold |
| XcPV1 C-terminal region | monomer | 38.1 | none above the noise floor | – | no interpretable model |
| XcPV1 N-terminal region | monomer | 36.4 | none above the noise floor | – | no interpretable model |

### The orthomyxovirus envelope protein is a gp64-like class III fusion protein

The XcOV1 ectodomain models as a trimer of mean pLDDT 85.7, with centroid angles of 119.9°, 120.0° and 120.1° and an interface of 108 residues per protomer pair (Figure 5a,b). Near-exact three-fold symmetry follows from presenting three identical chains to the predictor and is not itself evidence about the protein; the interface size and the per-residue confidence are. Its protomer superposes on baculovirus gp64, the prototype class III fusion protein [25], at TM 0.786, far above any class II reference (0.264 to 0.265) and above the elongated class I reference paramyxovirus F (0.668). gp64-related envelope proteins are the hallmark of thogoto- and quaranjaviruses and carry demonstrated fusion activity in that group [17], so structure and phylogeny agree. We describe this protein as a gp64-like class III fusion glycoprotein rather than as a haemagglutinin.

**Figure 5.**
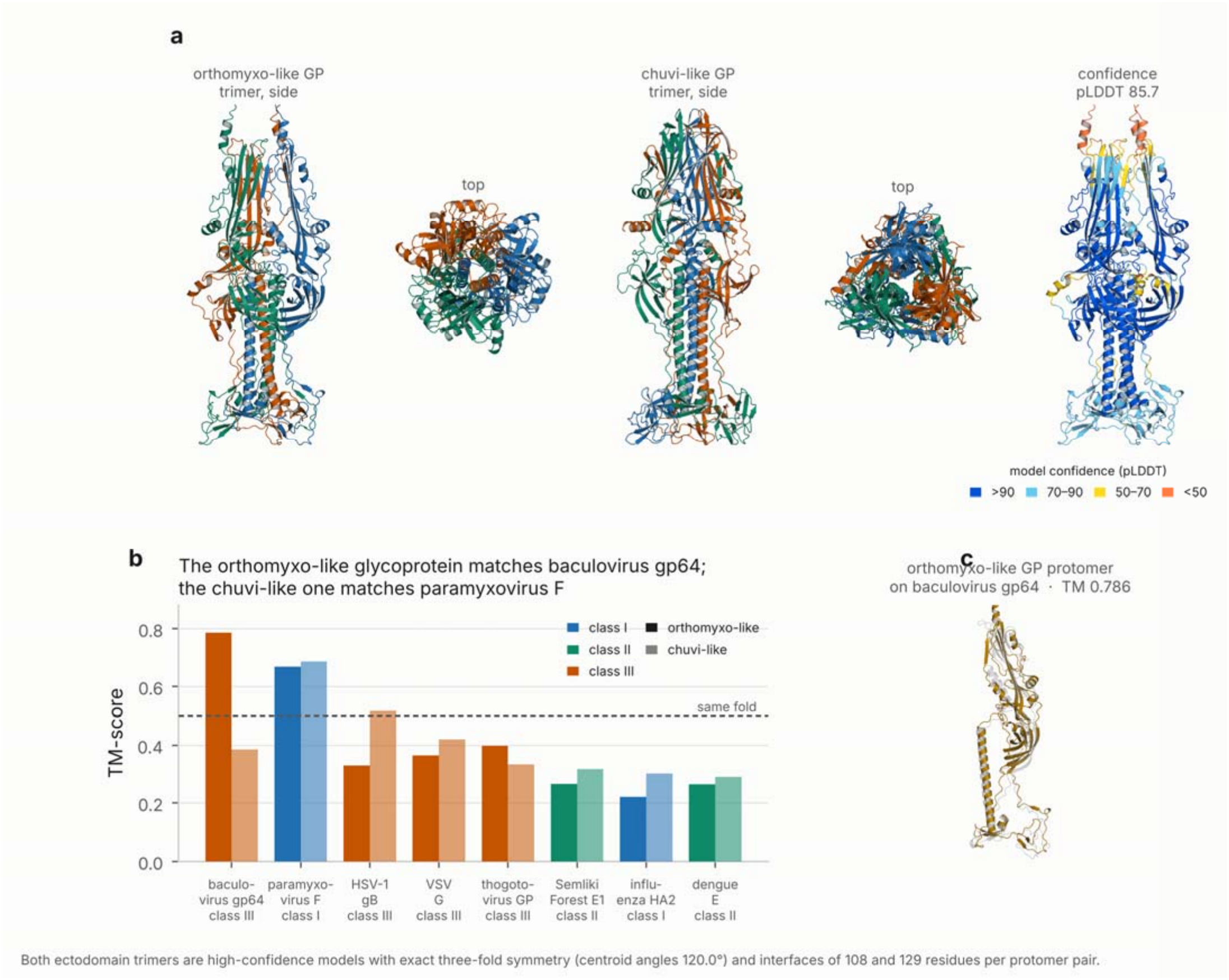
Both envelope glycoproteins model as three-fold symmetric trimers of different fusion classes. (**a**) Ray-traced models, left to right: the orthomyxo-like virus 1 glycoprotein ectodomain trimer in side and top view, the chuvi-like virus glycoprotein ectodomain trimer in side and top view, with chains coloured separately, and the orthomyxo-like trimer coloured by AlphaFold confidence band. Both trimers are high-confidence models, mean pLDDT 85.7 and 83.6, with interfaces of 108 and 129 residues per protomer pair; centroid angles are 119.9°, 120.0° and 120.1° for the orthomyxo-like trimer and 119.8°, 120.1° and 120.2° for the chuvi-like one. (**b**) TM-scores of each protomer against references for the three viral fusion-protein classes, with the conventional same-fold threshold of 0.5 marked. The orthomyxo-like protomer matches baculovirus gp64, the prototype class III protein, at 0.786, far above any class II reference (0.264 to 0.265); the chuvi-like protomer matches paramyxovirus F at 0.685, ahead of herpesvirus gB at 0.517 and gp64 at 0.386, a class I assignment. (**c**) Superposition of the orthomyxo-like glycoprotein protomer on baculovirus gp64 (3DUZ, grey) at TM 0.786. Source data in Table S29.

### The chuvirus glycoprotein is class I

The XcCV ectodomain likewise models as a high-confidence trimer, mean pLDDT 83.6 with 90.3% of residues above 70, three-fold symmetric and with a 129-residue interface (Figure 5c,d). Its protomer matches paramyxovirus F at TM 0.685, ahead of herpesvirus gB at 0.517 and of gp64 at 0.386. A class I assignment is consistent with the position of Jingchuvirales beside Mononegavirales [16], within which the paramyxovirus F protein is the archetype. This supersedes an earlier assignment of this protein to class III, which rested on a herpesvirus gB match obtained from a lower-confidence model of the monomer. The trimer is both the biologically relevant state and the better model, and it separates F from gB by a clear margin.

### The bunya-like virus nucleoprotein adopts the phlebovirus fold

The best model of the set matches the nucleoproteins of Toscana, Granada and Rift Valley fever viruses, all *Phenuiviridae*. This resolves the discordance between the L protein, whose best matches carried *Phenuiviridae* labels, and the nucleoprotein, whose best matches carried labels referring to *Elliovirales*: the fold is phleboviral.

### The chaq-like protein carries a jelly-roll capsid fold distinct from the partitivirid capsid

The 327-residue product of XcCLV ORF1 has no detectable domain, no polymerase motif and no database relative above 29.4% identity. Its model matches satellite tobacco mosaic virus capsid at TM 0.707 and a range of small icosahedral RNA virus capsids at 0.51 to 0.69, against the measured floor of 0.22 to 0.38, and its confident core of 124 residues is 54.8% β-strand against 15.3% α-helix, the composition of a jelly-roll capsid (Figure 4b; Tables S24, S50). Measured over the whole model the same fractions are 22.9% β-strand against 31.2% α-helix, because 62% of the model lies below pLDDT 70 and is disordered coil, including a basic amino-terminal arm. The confident core is not one compact block: its longest continuous run above pLDDT 70 is 41 residues (Table S50). The equivalent arms are unmodelled in the crystal structures of the reference capsids, and the comparison of amino-terminal charge was therefore made on full deposited sequences rather than on modelled coordinates (Table S30).

The possibility that this protein is a second structural protein of the co-occurring partitivirus is excluded directly. The capsid encoded by XcPAV RNA2 was modelled from this library and validates as a partitivirid capsid in its own right: TM 0.463 and 0.459 to the two published partitivirid capsid structures, a confident core that is 40.1% α-helix against 8.9% β-strand, and a two-fold dimer with a 50-residue interface, the assembly from which partitivirids build their quasi-T=2 shells (Figure 4d). Against that capsid, XcCLV ORF1 scores TM 0.223, indistinguishable from the floor and from its score against a triosephosphate isomerase barrel (0.217).

Within the jelly-roll superfamily the references resemble one another no more closely than they resemble this protein: satellite tobacco mosaic virus and ryegrass mottle virus capsids align at 0.604, and a bacterial jelly-roll of no viral relevance reaches 0.622 against our model (Figure S14b). TM-score therefore does not discriminate a satellite capsid from the capsid of an autonomous small RNA virus. A pentamer model was also computed and is not interpretable: mean pLDDT 45.7 with 4.2% of residues above 70, so the five-fold symmetry it displays reflects the stoichiometry requested of the predictor and is not evidence of a capsid pentamer (Table S23).

### No capsid fold is predicted in either domain-free region of picorna-like virus 1

The two regions of the XcPV1 polyprotein that carry no sequence-detectable domain were modelled separately, and neither folds (Figure S17; Tables S31, S49).

The amino-terminal 733 residues occupy the position held by the capsid proteins in XcPV2 and XcPV3, so this region is where a capsid would lie if XcPV1 encodes one. Its model has a mean pLDDT of 36.4 over Cα atoms, with a single residue reaching 70.6 and none higher, 82% of residues below 50, and no two consecutive residues above 70. The coordinates are extended rather than compact, with a radius of gyration of 39.9 Å against the roughly 26 Å expected of a folded globule of this size, so the model describes an unfolded chain and no fold comparison against the capsid panel is warranted. A jelly-roll capsid domain is a compact, independently folding unit of 200 to 250 residues, and three such domains in tandem would be expected to model with confidence even where their linkers did not.

The 1,368 residues between the polymerase domain and the polyprotein terminus (positions 2,470 to 3,837) behave the same way, returning a mean pLDDT of 38.1, a longest confident stretch of seven residues, and a whole-model predicted aligned error of 30.0 Å, the ceiling value, so no part of that region is placed consistently relative to any other. This region is nonetheless not idiosyncratic in sequence: it matches “hypothetical protein 2” of several Hubei picorna-like viruses (15.8% identity over 739 residues, *E* = 1.9 × 10 ¹ ) and protein P2 of *Acyrthosiphon pisum* virus (32.2% over 102 residues), so it is a conserved but uncharacterised module shared among invertebrate picorna-like viruses.

Both results carry the same caveat. AlphaFold confidence depends on the depth of the multiple sequence alignment available, and XcPV1 is the most divergent virus in this set, with nine described relatives at 24 to 32% identity. Low predictor confidence on a divergent viral sequence with a shallow alignment is not by itself evidence of disorder [26]. Neither the sequence nor the predicted structure of XcPV1 provides evidence of a capsid, and the absence of such evidence does not establish that the virus lacks one.

### A transcribed endogenous viral element and older virus-derived sequence in the flea genome

Screening all twenty scaffolds against the *X. cheopis* genome assembly separates them cleanly. Nineteen have no counterpart in the genome at nucleotide level under a threshold of *E* ≤ 1 × 10 □¹ □. The twentieth, the 1,958 nt scaffold previously assigned as the nucleoprotein segment of orthomyxo-like virus 2, matches genomic scaffold JBGSYW010001722.1 at 99.8% nucleotide identity over 1,661 bp, spanning positions 106,821 to 108,481 (Table S52). At that identity the sequence is a transcribed element of the flea genome, not an exogenous virus.

The contig also spans more than one genomic copy. Bases 1,680 to 1,958 match a different scaffold, JBGSYW010003978.1, at 85.0%, and a third region matches JBGSYW010001867.1 at 91.6% (Table S52), the pattern expected when an assembler collapses members of a multi-copy element family, and consistent with the copy-number variation reported for flea genomes generally [11]. A collapsed multi-copy element accounts for two features of the original annotation: the open reading frame ran off the end of the contig without a termination codon, and the best database match reached only 42.5% identity to a coleopteran orthomyxo-related virus.

Reads place the element in its genomic context directly. Across the locus with 2.9 kb of upstream and 2.3 kb of downstream flanking sequence, coverage runs continuously from host sequence into the virus-derived block, and twenty-two reads span the 5′ host-virus junction with at least 25 nt on either side (Figure 6a,b). The flank those reads begin in is unambiguously host: it has no viral similarity at *E* ≤ 1 against viral RefSeq, and it occurs at 94.8 to 95.0% identity on three further *X. cheopis* scaffolds, so it is a multi-copy host repeat. That repetition inflates the apparent depth of the flank through multiply mapping reads, but it cannot inflate the junction count, because a junction-spanning read must carry both the repeat and the virus-derived sequence and is therefore specific to this locus. The two internal boundaries of the element are crossed by one and two reads respectively, consistent with the 4.7-fold and 8.4-fold coverage available there, and no read spans the 3′ boundary back into host sequence. The element is therefore anchored by reads at its 5′ end only, and we do not treat its internal structure or its 3′ limit as equally well supported.7- and 8.4-fold coverage available there, and we do not treat the internal structure as equally well supported.

**Figure 6.**
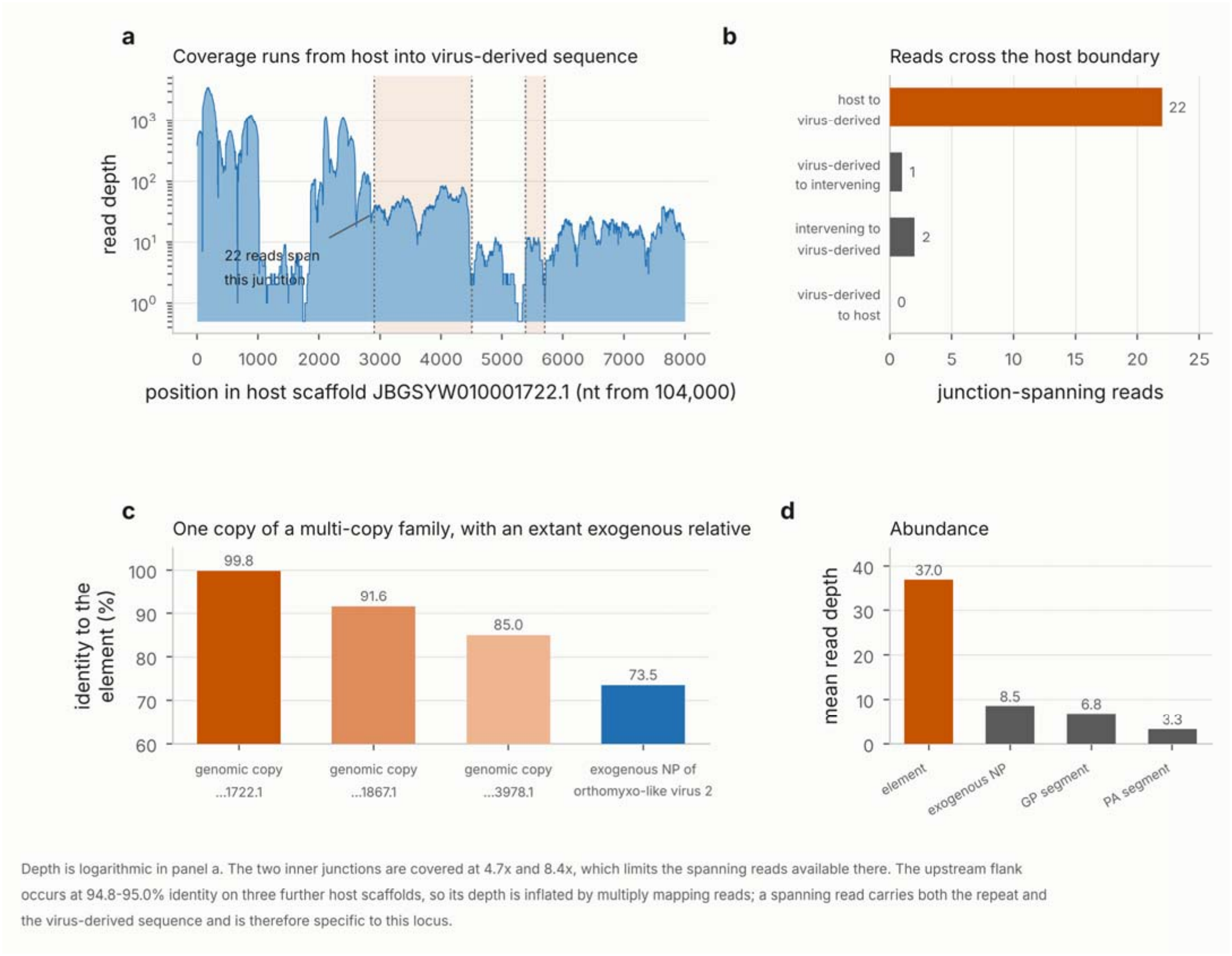
Read-level evidence that one scaffold is a transcribed element of the flea genome. (**a**) Per-base coverage across the genomic locus on *X. cheopis* scaffold JBGSYW010001722.1, with 2.9 kb of upstream and 2.3 kb of downstream flanking sequence, on a logarithmic scale. Coverage runs continuously from host sequence into the virus-derived block; the virus-derived segments are shaded and the four boundaries marked. (**b**) Reads spanning each boundary with at least 25 nt on either side. Twenty-two reads cross the 5′ host-virus junction; the two internal boundaries, covered at 4.7-fold and 8.4-fold, are crossed by one and two reads respectively, and no read crosses the 3′ boundary back into host sequence. (**c**) Nucleotide identity of the element to the three paralogous genomic copies across which the contig is assembled, and amino acid identity to the exogenous nucleoprotein of orthomyxo-like virus 2 recovered by reassembly. (**d**) Mean read depth of the element against the exogenous nucleoprotein and the two exogenous segments of orthomyxo-like virus 2. Source data in Tables S3, S38 and S39.

Read-level variation supports the same conclusion from a third direction. The element has 1,392 positions covered at least 20-fold and not one variable site, where every exogenous sequence with comparable breadth carries polymorphism. A single genomic locus transcribed from one allele is expected to behave this way; a replicating RNA population is not. This also bounds the contribution of multiply mapping reads, since reads recruited from paralogues differing by 0.2 to 15% would introduce apparent variants at intermediate frequency and none is seen, so the depth at this locus is better explained by transcription of the locus itself than by cross-mapping.

Abundance supports the same conclusion independently. The element is represented at 36.9-fold mean depth, while the two genuinely exogenous segments of orthomyxo-like virus 2 sit at 6.8- and 3.3-fold. Were the three part of one virus, its nucleoprotein messenger would exceed its own glycoprotein messenger five- to eleven-fold while the virus as a whole remained the rarest in the library. Genomic identity and expression level agree, and the segment is reassigned here.

The exogenous counterpart of the element is present in the same library. The genuine nucleoprotein of orthomyxo-like virus 2, recovered as a separate contig with no counterpart in the flea genome, is 73.6% identical over the 512 aligned residues to the endogenous element. The flea genome therefore carries an integrated nucleoprotein gene derived from a close relative of a virus that is still infecting these fleas. The reassignment is confirmed from an independent direction, since were the element the virus’s own nucleoprotein there would be no second, non-genomic nucleoprotein at 73.6% identity in the same library. The integration is also recent enough in viral terms that its exogenous counterpart persists in the same host population, which distinguishes this element from most arthropod endogenous viral elements, known only as decayed traces of viruses with no identified close relatives [27,28]. Pairwise dN/dS between the element and the exogenous nucleoprotein is 0.0997 by the Nei-Gojobori method and 0.1489 by Li-Wu-Luo over the 512 codons of the alignment, with no internal termination codons, so the integrated copy has not accumulated the frameshifts and nonsense mutations expected of a long-decayed pseudogene.

The nucleoprotein phylogeny, re-inferred with the exogenous sequence included, places the element and its exogenous counterpart as each other’s closest relatives at 100/100 support, which is what 73.6% identity predicts, and places that pair inside a clade supported at 83.2/82 that otherwise comprises orthomyxovirus-derived sequences annotated from the genome assemblies of a flea beetle, a lepidopteran and other insects, together with one exogenous coleopteran orthomyxo-related virus (Figure S8). The phylogeny therefore does not separate the element from the exogenous virus, and we do not treat tree position as independent evidence for the reassignment; what it shows is that the exogenous virus belongs to the same lineage that has endogenised repeatedly across insects.

Protein-level screening reveals further virus-derived sequence with no exogenous counterpart in this library, representing older and independent integrations (Table S38). Orthomyxo-like nucleoprotein sequence occurs on the same genomic scaffold JBGSYW010001722.1 at 31.2% identity to the XcOV1 nucleoprotein, too divergent to derive from the recent integration. Bunyavirus-like nucleoprotein sequence occurs on JBGSYW010002425.1 at 41.2% identity to the XcBV nucleoprotein. Partitivirus-like capsid sequence occurs on at least five scaffolds at 60 to 80% identity to the XcPAV capsid, and a partitivirus RdRp element on JBGSYW010002530.1 is matched by many partitivirus references at up to 72.7% identity. Several of these integrated capsid sequences are more similar to the exogenous XcPAV protein than any described virus is, which places the integration events within the history of the lineage that XcPAV belongs to.

The virga-like replicase matches flea genomic sequence at 46 to 49% identity over residues 1,280 to 1,401, a window coinciding precisely with its macro domain at 1,274 to 1,403. Macro domains are of cellular origin and the flea encodes its own, so this reflects shared ancestry of a cellular module and not an integration event.

The flea genome therefore carries virus-derived sequence from at least three lineages, orthomyxovirus-like, bunyavirus-like and partitivirus-like, in states ranging from a recently integrated and still-transcribed element to degraded copies at the limit of detection. Endogenisation requires germline infection, so these elements record associations between these virus lineages and fleas extending well beyond the present-day infections sampled here. We are not aware of a previous paleovirological survey of the Siphonaptera.

### Replicating populations under purifying selection

Coverage and transcriptional architecture indicate that these templates are being copied, and read-level variation is consistent with it. The inference has a limit: the library pools whole bodies of many fleas, so polymorphism measures diversity among source templates and establishes replication somewhere in the sampled material rather than within flea tissue specifically. Calling variants from the pileup at positions covered at least 20-fold, with a minimum variant frequency of 2% supported by at least four reads, recovers 1,163 variable sites across the virome (Table S33). These divide into 988 synonymous, 113 non-synonymous and 62 non-coding changes, with no nonsense mutations anywhere (Figure S15). The uncorrected ratio of non-synonymous to synonymous variants is 0.11, and correcting for the roughly threefold excess of non-synonymous sites in a coding sequence brings it to approximately 0.04, so the constraint is stronger than the uncorrected figure suggests. This ratio is dominated by two genomes: picorna-like virus 3 and the virga-like virus together contribute 1,026 of the 1,163 variants. Eight scaffolds yield no variable sites at all, including picorna-like virus 1 with 4,449 positions at adequate depth, so the measure is estimable only for picorna-like virus 3, the virga-like virus, the bunya-like L segment and the chuvi-like structural segment, and we restrict the claim to those.

Nucleotide diversity is comparable only among scaffolds with adequate breadth, since π computed over a depth-filtered subset of a poorly covered scaffold is not a genome-wide estimate. Restricting to scaffolds with at least half their length covered at 20-fold, picorna-like virus 3 is the outlier at π = 0.038, six times the next highest value (virga-like virus, 0.0058) and an order of magnitude above the orthomyxo-like and chuvi-like segments (Table S34).

Three haplotypes underlie that excess. The assembler resolved the central 5,782 nt of XcPV3, corresponding to polyprotein residues 910 to 2,835, into three full-length, colinear haplotypes differing by 98.3 to 99.2% identity with no insertions or deletions. Read-level variant calling confirms the polymorphism independently, so these are co-circulating members of one intra-host population and not an assembly artefact. Across the three haplotypes dN/dS is 0.011 to 0.016 by the Nei-Gojobori method and 0.019 to 0.022 by Li-Wu-Luo, agreeing with the read-level estimate from an independent direction (Table S35). Two questions are beyond the resolution of these data. With 97 informative sites, a sliding-window analysis of selection along the polyprotein is underpowered. Incompatibility-based tests for recombination are inapplicable to three sequences, since three taxa cannot generate the four-gamete pattern such tests detect (Table S37), so whether these haplotypes have recombined would require read-level phasing to establish.

The chaq-like RNA carries six variable sites, of which five are synonymous, one is non-coding and none is non-synonymous. Under neutrality roughly three or four of five coding changes would be non-synonymous, so observing none has a one-tailed binomial probability of about 0.02 to 0.06. The direction is therefore suggestive of a maintained reading frame, but five coding sites cannot establish it.

### The library contains no viroids, ribozymes or obelisk-like elements

An RNA encoding a capsid and no polymerase belongs to a class of agents that metatranscriptomic surveys rarely screen for directly, so the library was searched for them systematically. Covariance models for 4,227 Rfam families [29,30] were scanned against the twenty viral scaffolds, against 213 circular candidates and, for a curated set of 34 subviral families, against the complete assembly of 74,428 contigs and 66.6 Mb. That set covered the pospiviroid RY motif, every hammerhead class, the hepatitis delta ribozyme together with the two *Anopheles* delta ribozymes, the hairpin ribozyme including two families built from viral metatranscriptomes, twister, twister-sister, pistol, hatchet, glmS, CPEB3, CoTC, Hovlinc, GIR1, and the satellite cis-regulatory and cap-independent translation elements (Table S40).

No viroid motif, self-cleaving ribozyme or satellite cis-element occurs anywhere in the library, and no terminal or intergenic conservation signal survives the cross-virus null (Tables S42, S43). The only hit among the circular candidates was a tRNA, consistent with a tandem array and not with a circular RNA (Table S41). Protein-level searches against the complete assembly were likewise negative for delta antigens, ambiviruses, mitoviruses and narnaviruses at *E* ≤ 10□□, and for Oblin-1, the obelisk marker protein [31], at a deliberately permissive *E* ≤ 1. A feature-based screen for obelisk-like elements across all 72,465 contigs between 200 and 6,000 nt, combining a mismatch-tolerant test for circular permutation with a filter for a 700 to 1,600 nt circle carrying a 120 to 350 codon reading frame, returned two candidates, both of which resolve to host sequence: a tandem repeat array of an *X. cheopis* scaffold, and an AT-rich low-complexity repeat whose periodicity generates a spurious asparagine-rich reading frame.

All twenty viral scaffolds are linear by the terminal direct repeat test, XcCLV among them, so that sequence is neither circular nor viroid-like. This removes a third reading of it alongside the two considered above.

### A densovirus, a fifth picorna-like virus and the orthomyxovirus nucleoprotein

The contigs analysed above derive from a Trinity assembly [32]. Reassembling the same run with rnaSPAdes [33] yielded 74,428 contigs, of which 23,882 exceed 700 nt. Translated search of these against 722,738 viral RefSeq proteins with MMseqs2 [34] returned hits for 5,156 contigs, though the great majority are not viral in origin. Of 3,010 contigs with strong hits, 2,883 (96%) match the *X. cheopis* genome and represent host transcripts, endogenous elements and LTR retrotransposons, while the apparent abundance of nucleocytoplasmic large DNA virus signal resolves almost entirely into conserved cellular genes those viruses encode, among them RNA polymerase II subunits, elongation factor 2, Hsp70, aminoacyl-tRNA synthetases and ubiquitin-activating enzyme (Table S47). A further 44 contigs correspond to viruses already described here, and the abundance share of each virus in the mapped pool is given in Table S6. Sixty-seven survived all filters, and three proved informative (Table S48).

### A densovirus

Two contigs encode a complete 596-residue capsid protein and a 550-residue NS1, at 25.6- and 24.2-fold mean depth with full coverage. The capsid is 43.0% identical to *Culex pipiens densovirus* VP1 and the NS1 50.5% identical to *Mythimna loreyi densovirus* NS1, placing the virus in the *Densovirinae* (Figures S11, S12). Neither contig has any counterpart in the *X. cheopis* genome by BLASTN or TBLASTN and both open reading frames are intact. The capsid and NS1 products lie on separate contigs, so their strand relationship and physical linkage are not established, and we do not infer an ambisense genome organisation from them; they are assigned to one virus on comparable depth and on their joint position within the *Densovirinae*. Transcripts of both are present, as expected of a replicating densovirus. Three further contigs carry densovirus NS1 sequence 68%, 37% and 54% identical to this virus and therefore belonging to distinct densovirus lineages; at 13.6-, 6.3- and 1.2-fold depth these are reported as additional densovirus-like sequences whose status as co-infecting viruses or as integrations absent from the reference assembly is unresolved.

### The nucleoprotein of orthomyxo-like virus 2

A 1,630 nt contig encodes a 515-residue product matching the nucleoproteins of *Quaranjavirus johnstonense*, Lake Chad virus, Tyulek virus and *Quaranjavirus quaranfilense* at 25 to 27% identity. It has no counterpart in the flea genome and is 73.6% identical over the 512 aligned residues to the endogenous element. Its depth of 8.5-fold with complete coverage sits with the glycoprotein (6.8-fold) and PA (3.3-fold) of orthomyxo-like virus 2 rather than with the endogenous element (36.9-fold). It is therefore the nucleoprotein of that virus, which the original assembly did not recover.

### A fifth picorna-like virus

A 2,108 nt contig at 16.7-fold encodes a 677-residue product 27.7 to 31.7% identical to *Hubei picorna-like viruses* 31, 44 and 33, and no more than 27.9% identical to any virus described here, with a second 750 nt contig at 5.4-fold apparently from the same virus. The genome is incomplete and the virus is reported as a partial sequence.

### Host association of the recovered viruses

A whole-body, pooled library from fleas taken off a rat cannot distinguish a flea virus from a blood-meal, microbiome or parasite virus by sequence similarity alone. Four independent lines of evidence bear on the question, and they do not point the same way for every virus.

### Host genome screening excludes integration for all but one sequence

Nineteen of twenty scaffolds have no nucleotide counterpart in the 691.8 Mb *X. cheopis* assembly, which excludes the possibility that they are host transcripts of integrated origin.

### Transcriptional architecture matches viral biology

Three segmented negative-strand viruses show the expression hierarchy their replication strategy predicts, with structural-gene messengers far exceeding polymerase messengers (Figure 1b). For orthomyxo-like virus 1 the five segments rank glycoprotein 65-fold, nucleoprotein 41-fold, PA 15-fold, PB2 14-fold and PB1 11-fold. For the chuvi-like virus the structural segment exceeds the L segment 35-fold. These gradients are generated by transcription from a replicating template, are not a property of co-purified or ingested RNA, and provide evidence for segment co-assignment independent of sequence similarity.

### Codon usage separates the viruses into two groups

Measured against 68,000 codons from 384 conspecific *X. cheopis* coding sequences, relative synonymous codon usage correlates with the host at *r* = 0.94, 0.91, 0.86 and 0.83 for the four picorna-like viruses and 0.90 for the virga-like virus (Figure S16). Their GC content at third codon positions, 26.5 to 32.4%, brackets the host value of 31.5% (Tables S8, S9). These are the viruses wholly dependent on host translation, and the correspondence is consistent with sustained adaptation to the flea’s translational machinery. The segmented negative-strand and double-stranded viruses correlate less closely, between 0.55 and 0.76, which is unsurprising given the compositional constraints imposed by their own transcription machinery. This measure is correlative, and genome-wide nucleotide composition contributes to it, so it is reported as supporting evidence only.

### Close relatives of four viruses were themselves recovered from fleas

XcPV2 is 87.5% identical to ACT flea iflavirus from fleas on Australian rabbits and 48.9% to Watson virus from native Australian fleas [6], XcPV4 is 80.8% identical in capsid to Qinghai flea virus from Chinese fleas, and XcOV2 groups with Lestrade virus from Australian *Pygiopsylla* [6] and with an orthomyxo-related virus of the European hen flea *Ceratophyllus gallinae* [5]. Independent recovery of near relatives from fleas on four occasions, on three continents and from four flea-host systems, is difficult to reconcile with a diet or contamination origin.

### The chaq-like RNA replicates, and its host remains unresolved

XcCLV behaves unlike the others on every sequence-based measure. Its codon usage is the most divergent from the host of any sequence here, at *r* = 0.33 with third-position GC of 46.9% against the host’s 31.5%; its single open reading frame encodes no recognisable domain and no polymerase motif; and its best match in the entire non-redundant database is 29.4% identity to a chaq-like virus from *Aedes* mosquitoes. Its 327 codons also make the codon-usage estimate the least precise in the set. The RNA is replicating, carrying six intra-host variable sites, five of them synonymous and none non-synonymous, and polymorphism maintained under purifying selection requires replication. It is not endogenous, returning no hit against the flea genome assembly at *E* ≤ 10⁻³. It is linear, with no terminal direct repeat of the kind a circular template leaves in an assembly. And its product carries a capsid fold distinct from the capsid fold of the partitivirus it accompanies.

An entity that encodes a capsid but no polymerase must obtain a polymerase from somewhere, and no candidate partner beyond XcPAV was recovered, since no other polymerase-encoding contig at comparable abundance was found in the assembly. An alternative we considered and regard as less likely is that XcCLV is a virus of a eukaryotic microbial associate of the flea, since chaq-like sequences have narnaviral affinities and the trypanosomatid parasites of fleas are known to carry narnaviruses [9].

The partiti-like virus warrants a related caution. Partitiviruses infect fungi, plants and protists as well as arthropods [21], and the flea genome carries partitivirus-derived elements at higher identity to XcPAV than any described virus reaches. Its host assignment is weaker than that of the picorna-like, virga-like, chuvi-like and orthomyxo-like viruses.

## Discussion

A single archived transcriptome of *Xenopsylla cheopis* contains eleven RNA viruses, a capsid-encoding chaq-like RNA with no polymerase of its own, a single-stranded DNA densovirus and a transcribed endogenous viral element. The richness is comparable to that reported by dedicated flea surveys, eighteen viruses from fifty-two Australian fleas [6] and nineteen from marmot-associated *Oropsylla silantiewi* [8], which suggests that the virome described here is neither unusually rich nor exhausted by one pooled library from one locality. That a DNA virus is among them reflects the fact that a polyadenylation-selected RNA library reports transcription, not genome type, and densoviruses, which transcribe polyadenylated messengers, are recoverable from such data even though their genomes are not.

### Flea-associated virus lineages are globally distributed

The most consistent signal in these data is that the closest relatives of these viruses are, repeatedly, viruses of other fleas on other continents. XcPV2 is 87.5% identical to ACT flea iflavirus from fleas on Australian rabbits and 48.9% to Watson virus from native Australian fleas; XcPV4 is 80.8% identical in capsid to Qinghai flea virus from Chinese fleas; XcOV2 groups with Lestrade virus from Australian *Pygiopsylla* and with an orthomyxo-related virus of the European hen flea. Four such links, in three virus families, arising independently in datasets generated by different groups [5,6], are not readily explained by diet, contamination or chance.

*X. cheopis* is a cosmopolitan parasite of commensal rodents and has been moved around the world by them for centuries. A virus lineage maintained in fleas, particularly one transmitted vertically as insect partitiviruses are [35], would be carried along the same routes. The 87.5% identity between a Chinese rat flea virus and an Australian rabbit flea virus indicates recent connection and not ancient co-divergence. The comparison also has a limit worth drawing, since the Qinghai-Tibet study found viruses at 96.0 to 99.8% polymerase identity shared between sympatric ticks and fleas [8], so identities in the upper ninetieth percentile can reflect contemporary interspecies transmission at one site, while the values we observe between continents sit well below that range. Accumulating flea viromes from more localities would allow the two processes to be separated and would calibrate how flea-associated lineages move.

### No evidence of vertebrate association

Every virus here falls among invertebrate-associated lineages. The orthomyxo-like viruses group with insect orthomyxo-related viruses and thogoto- and quaranjavirus relatives rather than with influenza viruses, and their envelope proteins are gp64-like, not haemagglutinin-like. The bunya-like virus falls among invertebrate phenuivirus relatives, not among the arboviral genera of medical importance. The picorna-like viruses fall among iflaviruses and dicistroviruses, which are insect viruses [12,13]. Despite the fleas having been collected from *Rattus tanezumi*, no sequence groups with a vertebrate-infecting lineage.

This agrees with the one previous study designed to test the question directly. A comparison of wild rabbits with their fleas and flies found viral contigs from six shared families in both host types, yet those contigs clustered in distinct host-dependent lineages, and no complete genome of a vertebrate-associated virus was recovered from any ectoparasite, although small numbers of reads from rabbit lagoviruses and astrovirus were present in flies and were interpreted as mechanical carriage [7]. Our data are consistent with that result in a different flea-host system, and the absence of vertebrate-associated lineages carries particular weight in a vector sampled precisely because of what else it transmits.

### A virus-like segment that belongs to the flea genome

One sequence virus like sequence is an element of the flea genome, at 99.8% nucleotide identity. Three independent lines agree: genomic identity, an abundance decoupled from the virus it was assigned to, and a phylogenetic position consistent with an insect orthomyxovirus lineage that has endogenised repeatedly. Twenty-two junction-spanning reads place the element in its genomic context directly.

The *X. cheopis* genome assembly used to detect the element was released in 2025, a decade after the library was sequenced. Metatranscriptomic virus discovery in arthropods has expanded far faster than the reference genomes needed to exclude endogenous elements, and for most invertebrates no assembly exists even now. Where one does, screening against it should be routine, and virome inventories assembled before the host genome became available are worth revisiting. The scale of the problem is apparent in our own reassembly, where 2,883 of 3,010 contigs with convincing viral matches proved to be host sequence.

Flea genomes make this test both more necessary and harder to interpret. The cat flea assembly showed gene duplication across roughly 38% of protein-coding genes and genome sizes varying by more than 100 Mb between individuals, with comparable variation inferred for *X. cheopis* [11]. The element described here sits in exactly that context: it spans three paralogous genomic copies at 85.0 to 99.8% identity, its host flank recurs on three further scaffolds at 94.8 to 95.0%, and its apparent transcript abundance is inflated by multiply mapping reads. Copy-number variation on this scale means that the depth of a virus-derived locus in an unphased short-read dataset is not a reliable guide to its expression, and that junction-spanning reads, which are locus-specific, carry the argument where coverage cannot.

### Paleovirology of the Siphonaptera

Beyond the single recent integration, the flea genome carries virus-derived sequence from at least three lineages in varying states of decay: orthomyxo-like and bunya-like nucleoprotein elements, and partitivirus-like capsid and polymerase elements on multiple scaffolds. That several partitivirus-derived capsid sequences are more similar to the exogenous XcPAV protein than any described virus is places those integrations within the recent history of the lineage now infecting the flea.

The orthomyxovirus-derived elements have close counterparts in other insect orders. The nucleoprotein phylogeny places the *X. cheopis* element within a clade composed almost entirely of genome-annotated sequences from other insects, two chrysomelid beetles, a coccinellid and four lepidopterans. Endogenous viral elements are widespread in arthropod genomes and commonly give rise to PIWI-interacting RNAs, with unclassified single-stranded RNA virus and bunya- or orthomyxo-like elements the most frequently represented classes across 48 surveyed species [51]. A systematic survey of the rice stem borer *Chilo suppressalis* recently identified fifteen non-retroviral endogenous viral elements, thirteen of them derived from Orthomyxoviridae and clustering with the quaranjaviruses, sharing 49 to 77% identity with known exogenous viruses, distributed across multiple chromosomes in both orientations and giving rise to abundant piRNA-like reads [36]. A comparable survey of ten tephritid fruit flies found a smaller nrEVE repertoire dominated by negative-sense RNA virus structural genes, with low similarity to currently circulating viruses [28]. Orthomyxovirus nucleoprotein elements are therefore distributed across at least Coleoptera, Lepidoptera, Diptera and Siphonaptera, and in the two systems examined systematically they derive preferentially from the quaranjavirus lineage, which is also the affinity of the exogenous virus here.

Whether this reflects an ancient integration predating the divergence of these orders, or repeated independent endogenisation from a widespread insect orthomyxovirus lineage, cannot be settled from the present sampling. The moderate support for that clade and the absence of flanking genomic context for most published elements argue for treating the question as open, and the *Chilo* result, in which thirteen elements of one family occupy multiple chromosomes in one genome, is more consistent with repeated integration than with a single ancient event. Either way, endogenisation requires germline infection, so these elements record associations between insects and these virus lineages that long predate the infections sampled here.

### An endogenous element and its exogenous relative in the same host population

The orthomyxovirus nucleoprotein element differs from most described endogenous viral elements in one respect. Endogenous viral elements are normally described as molecular fossils, sequences whose exogenous counterparts are extinct, undiscovered or known only from distant relatives, so that the integration can be dated only against the host phylogeny [27,28]. Here the integrated nucleoprotein and the nucleoprotein of a virus actively infecting the same flea population differ by 26.5%, and the exogenous relative was recovered from the same library.

That configuration supports questions endogenous viral elements usually cannot. The two sequences bound the divergence accumulated since integration, and the exogenous virus provides a reference against which the element’s decay, its chimeric structure across paralogous copies and its truncated reading frame, can be assessed directly instead of by inference. The dN/dS of 0.10 to 0.15 between them, with no internal termination codon across the 512 aligned codons, is lower than expected of a locus evolving neutrally since integration, though the comparison cannot separate selection acting on the element from the purifying selection acting on its exogenous relative, and we do not interpret it as evidence of function.

Whether the element retains any function is not addressed by these data. It is transcribed at 36.9-fold, above the exogenous virus, yet transcription of an integrated locus implies neither translation nor a role, and the apparent depth is inflated by the multi-copy structure discussed above. In *Aedes* mosquitoes, endogenous viral elements enriched in piRNA clusters generate piRNAs that can silence cognate incoming viral genomes, which has been proposed as a form of inherited antiviral immunity [27,29]; equally, work on chikungunya virus in *Aedes albopictus* found that infection generated no new elements and that piRNAs derived from existing ones correlated instead with differential expression of an endogenous transcript, so the function of these elements need not be antiviral at all [37]. Small RNA sequencing from *X. cheopis*, which does not exist, would be required to place this element in either category, and the element described here is an unusually favourable case for that experiment because its exogenous target is known and available.

### A capsid-encoding RNA without a polymerase

Interpretation of XcCLV rests on structure, because sequence similarity ceased to be informative at 29% identity. That evidence extends far enough to assign a fold: a 124-residue confident core that is 54.8% β-strand, matching small icosahedral RNA virus capsids at TM 0.51 to 0.71 against a measured floor of 0.22 to 0.38. It extends far enough to exclude a specific alternative, because the capsid of the partitivirus in the same library, modelled here, scores 0.223 against it. It does not extend far enough to distinguish a satellite capsid from the capsid of an autonomous small RNA virus, since within the jelly-roll superfamily the references are no closer to each other than to this protein and a bacterial jelly-roll of no viral relevance scores 0.622. We therefore describe XcCLV as a capsid-encoding RNA carrying no polymerase, and leave open the question of what supplies that polymerase.

Work on galbut virus constrains the alternatives without settling between them. Chaq virus is still described as the likely satellite of galbut virus, yet it reassorts with the galbut segments and associates exclusively with two of three galbut clades [20], behaviour expected of a facultative supernumerary segment of a multipartite virus rather than of an independent satellite. Our data add a third insect order to the two in which the co-occurrence has been seen, and they add a structural observation that the *Drosophila* work did not have, namely that the chaq-like product adopts a capsid fold unrelated to the capsid of the accompanying partitivirus. That observation is compatible with either reading. A supernumerary segment of a partitivirus need not encode a partitivirid-type capsid, and an autonomous satellite would be expected not to.

Entities of this kind, short, polymerase-free, with capsid proteins diverged past the reach of profile methods, are systematically under-recognised in metatranscriptomic surveys, reported as hypothetical proteins of uncertain affiliation or discarded. Structure prediction now recovers them, and recent assessments of the field identify precisely this illumination of metagenomic dark matter, and the assignment of high-level taxonomy to orphan lineages, as among its most productive applications, while cautioning that integrating structural and sequence evidence raises unresolved theoretical problems [26]. Our experience supports both halves of that assessment. Calibration is the inexpensive safeguard and is rarely applied: aligning the reference set against itself costs nothing and fixes the scale on which a TM-score of 0.7 must be read. In this case it changed the conclusion, because a score that appeared diagnostic of satellite capsids proved to be matched by a bacterial protein of no viral relevance. A testable prediction follows from the co-occurrence pattern and not from the fold: partiti-like viruses and chaq-like RNAs should be found together across datasets more often than chance allows, and in three insect orders they now have been.

### Possible non-flea sources of the recovered RNA

The fleas were pooled, processed whole and taken from a live rodent, so several non-flea sources of RNA are possible. Blood-meal and host RNA would carry vertebrate-associated viruses, and none were found. Integration into the flea genome was tested directly and excluded for nineteen of twenty scaffolds. Viruses of eukaryotic microbial associates remain possible for two sequences: the chaq-like RNA, whose codon usage and absence of any coding signature set it apart, and the partiti-like virus, whose family includes fungal and protist viruses [21]. Trypanosomatid parasites of fleas are known to carry narnaviruses, leishbunyaviruses and leishmaniaviruses [9], and no sequence of those lineages was recovered here, which weakens but does not eliminate that route. Bacterial and phage origins are excluded by genome architecture and by the eukaryotic translational signatures of the coding sequences.

### Limitations

These results rest on one pooled library, from one locality, at one time point, generated with polyadenylation selection, which under-represents non-polyadenylated genomes and precludes any statement about prevalence, individual-level infection or tissue tropism. No virus was isolated and none was confirmed by an independent method such as RT-PCR, which should be the first step of any follow-up. Orthomyxo-like virus 2 remains incomplete, with no polymerase recovered. The partitivirus RdRp is a fragment lacking its catalytic motif. Codon-usage comparisons are correlative and partly driven by genome-wide base composition. The structural assignments rest on predicted structures and not on experimental ones, and the capsid question for picorna-like virus 1 remains open: neither of its two unassigned regions returns an interpretable model, and with nine described relatives at 24 to 32% identity the alignment available to the predictor is too shallow to distinguish an absent capsid from an unmodellable one. And the host assignment of two sequences remains unresolved.

### Outlook

The practical interest in this virome follows from the flea’s role as a vector. Whether any of these viruses affects flea fitness, longevity or vector competence for *Yersinia pestis* is unknown and cannot be inferred from sequence. Insect-infecting partitiviruses transmitted with near-perfect efficiency from either parent [35] offer, in principle, a route for introducing genetic material into flea populations, and viruses of this kind have been discussed as tools in other vectors; any such prospect depends on biology that has not been measured here. The immediate value of these sequences is as a reference set. They define what the principal plague vector carries and provide targets for prevalence screening.

## Materials and Methods

### Source data

All analyses derive from SRA run SRR2213661 (experiment SRX1173046, study SRP062986, BioProject PRJNA294233, BioSample SAMN04018083), a paired-end Illumina HiSeq 2000 library of 32,582,480 spots and 8,145,620,000 bases. The library was prepared from whole bodies of *Xenopsylla cheopis* collected from *Rattus tanezumi* in Lushui County, Yunnan, China, at 800 m elevation in July 2015, and is described in the archive as a transcriptomic, polyadenylation-based preparation. Viral contigs were originally assembled from this run with Trinity [32]; the present work re-analyses those contigs and re-derives all evidence from the original reads.

### Sequence reconciliation and open reading frames

Each supplied protein was mapped back onto its nucleotide scaffold by exhaustive six-frame translation and exact substring matching, recovering coding coordinates, strand, flanking untranslated regions and the presence of initiation and termination codons. Open reading frames not represented by a supplied translation were called *de novo* as the longest stop-to-stop frame in any of the six reading frames, and were accepted when the resulting translation reproduced a product already used elsewhere in the analysis. Nucleotide composition and mononucleotide-corrected dinucleotide odds ratios were computed per scaffold (Tables S5, S7). Sequence handling used Biopython [38].

### Read mapping and abundance

Reads were streamed directly from the archive with fastq-dump (SRA Toolkit 3.0.3) and aligned to the twenty viral scaffolds with Bowtie 2 v2.5.2 using --local --interleaved [39]; the reassembly-derived contigs were quantified separately against the same read set. Alignments were sorted and indexed with SAMtools v1.19.2 [40]. Per-base depth was computed over all positions at a mapping-quality threshold of 10. Abundance is reported as reads per million of the whole library and as RPKM; coverage evenness is reported as the coefficient of variation of per-base depth.

### Similarity searches

Predicted proteins were compared against the NCBI non-redundant protein database by remote BLASTP (BLAST+ 2.12.0) with an expectation threshold of 1 × 10⁻³ and low-complexity filtering disabled [41], and independently against a locally built database of 722,738 viral RefSeq proteins. Best hits are reported with percentage identity, query coverage and expectation value for the highest-scoring segment pair (Tables S10 to S12).

### Protein annotation

Proteins were submitted to InterProScan 5 through the EMBL-EBI REST interface [42], querying Pfam, CDD, SUPERFAMILY, Gene3D, FunFam, SMART, PRINTS, PROSITE profiles and patterns, PIRSF, HAMAP, NCBIfam, SFLD and PANTHER, together with Coils, MobiDBLite, Phobius, SignalP and TMHMM for disorder, coiled-coil, signal-peptide and transmembrane prediction (Tables S13 to S15, S17). RNA-dependent RNA polymerase catalytic motifs were located within InterProScan-delimited polymerase domains and verified against the canonical motif variants expected for each genome class.

### Phylogenetic analysis

For each lineage, reference sets were assembled from the highest-scoring BLASTP subjects and retrieved from NCBI. Sequences were aligned with MAFFT v7.505 under --auto [43]. Alignment columns with more than 50% gaps were removed, and sequences covering less than 20% of the retained columns were discarded. Maximum-likelihood trees were inferred with IQ-TREE v2.3.6 [44] under ModelFinder [45], restricted to the LG, WAG, JTT and Q.pfam exchangeability matrices with gamma-distributed and invariant-plus-gamma rate heterogeneity, selecting the best model by the Bayesian information criterion. Branch support was assessed by 1,000 ultrafast bootstrap replicates [46] and 1,000 SH-aLRT replicates, and is reported throughout as SH-aLRT / ultrafast bootstrap.

### Host association of reference sequences

The host of each reference virus in the phylogenetic datasets was taken from the /host, /lab_host or /isolation_source qualifier of its GenBank record and resolved to a higher taxon through NCBI Taxonomy, which avoids the misassignment of binomials that keyword matching on the host string produces. Of 436 distinct references across the twelve datasets, 390 carry a resolved host assignment, 340 of them through NCBI Taxonomy and 50 through keyword matching where the qualifier gave a common name rather than a binomial; the remaining 46 are labelled as not recorded rather than inferred (Table S21).

### Screening for endogenous viral elements

All viral proteins were compared against the *X. cheopis* genome assembly NIAID_Xche_1.0 (GCA_049309425.1; 691.8 Mb in 7,694 scaffolds) by TBLASTN at an expectation threshold of 1 × 10 , and all viral scaffolds by BLASTN at 1 × 10 □¹□ . A scaffold was treated as endogenous when it matched genomic sequence at high nucleotide identity over a substantial fraction of its length; protein-level matches without a nucleotide counterpart were interpreted as older, independent integrations of related viruses. Matches falling within domains of cellular origin were excluded from consideration as integrations. For the one scaffold meeting the endogenous criterion, the genomic locus was extracted with 2.9 kb of upstream and 2.3 kb of downstream flanking sequence and the complete library was mapped against it; a read was counted as junction-spanning when it aligned with at least 25 nt on each side of a host-virus boundary.

### Codon usage and compositional analysis

Host coding sequence was obtained from 1,306 *X. cheopis* mRNA records in GenBank, from which the longest open reading frame of each was extracted; 384 sequences of at least 300 nucleotides were retained, giving 68,000 host codons. Relative synonymous codon usage was computed for concatenated coding sequence of each virus and of the host set, and their similarity expressed as the Pearson correlation across all synonymous codons. Dinucleotide representation was computed as observed over expected, with expectation taken from mononucleotide frequencies. The effective number of codons was compared against third-position GC with reference to the expectation under no selection [47].

### Reassembly and virus screening

The archived run was reassembled with rnaSPAdes 3.15.5 under default parameters [33], yielding 74,428 contigs. Contigs of at least 700 nt were compared against 722,738 viral RefSeq proteins by translated search with MMseqs2 (sensitivity 5.7, expectation 1 × 10□□) [34]. Contigs with strong hits (bitscore ≥ 80 over ≥ 60 aligned residues) were screened by BLASTN against the *X. cheopis* genome at 1 × 10 □²□ and against the viruses already described here at 1 × 10 □¹□ , and hits to proteins that nucleocytoplasmic large DNA viruses share with their hosts (RNA polymerase subunits, elongation factors, chaperones, aminoacyl-tRNA synthetases, ubiquitin pathway components, reverse transcriptases and transposases) were excluded as uninformative. Surviving contigs were characterised as above and quantified by mapping the full read set.

### Structure prediction and structural comparison

Selected proteins, domains and oligomeric assemblies were modelled with AlphaFold through the AlphaFold Server [22]. Model quality is reported as mean pLDDT over Cα atoms throughout, and models below a mean pLDDT of 50 are reported as uninterpretable. Secondary-structure fractions over a confident core are computed by running DSSP once on the complete model and then tallying the residues whose Cα pLDDT exceeds 70, because extracting the core first removes the neighbours that donate the hydrogen bonds defining each element; the size of the core and the longest continuous confident run are both reported (Table S50). Models were searched against the AFDB50 and PDB100 databases with Foldseek in 3Di+AA mode [23] (Tables S23, S32). Quantitative fold comparison used TM-align through the tmtools interface [24]. TM-score depends on the chain used for normalisation, and the references here span 112 to 505 residues, so normalising by the shorter chain of each pair places short references and long references on different scales.

Scores are therefore reported under both normalisations (Table S51); the text quotes the shorter-chain value, which is the appropriate statistic for detecting a domain within a larger protein, and every conclusion was additionally checked under query-length normalisation against the confident core, on which footing the fold-negative floor is 0.25 to 0.31. Because TM-score is not interpretable without a reference scale, every comparison panel was calibrated by aligning its members against one another, including proteins of unrelated fold (cytochrome *c*′, T4 lysozyme, triosephosphate isomerase and intestinal fatty-acid binding protein); the resulting distribution defines the fold-negative floor quoted in the text.

Secondary structure content was computed with DSSP 4.2.2 [48] and is reported both for whole models and for the subset of residues above pLDDT 70, since low-confidence coil otherwise dilutes the fractions. Where amino acid composition of reference capsids is compared, the full deposited sequence is used rather than the modelled coordinates, because crystal structures routinely omit disordered amino-terminal arms. Assembly symmetry was assessed from the angles between chain centroids projected onto the plane normal to the assembly axis, and interfaces as the number of residues within 8 Å of another chain (Tables S23, S24, S26 to S28). Oligomer renderings were ray-traced in PyMOL 2.5; superpositions use the combinatorial extension algorithm. The two regions of the picorna-like virus 1 polyprotein carrying no sequence-detectable domain were modelled as separate monomeric chains, residues 1 to 733 and 2,470 to 3,837. Compactness of those models was assessed as the radius of gyration over Cα atoms against the value expected for a folded globule of equal length. Preliminary single-sequence modelling with ESMFold returned mean pLDDT of 30 to 45 for these proteins and was not used for any reported assignment.

### Intra-host variation

Variants were called from the read pileup produced by samtools mpileup with base quality ≥ 25, mapping quality ≥ 20 and a depth cap of 100,000, with base-alignment quality recalculation disabled and anomalous read pairs retained (-B -A), at positions covered at least 20-fold, requiring a minimum variant frequency of 0.02 supported by at least four reads. The last two options raise the variant count relative to the defaults and are stated here because the totals below depend on them. Coding effects were assigned by locating each coding sequence on the mapping reference through six-frame translation of the predicted protein, so that variant annotation is independent of the coordinate conventions of the original submission. Nucleotide diversity is reported as mean per-site heterozygosity over positions passing the depth filter, together with the fraction of each scaffold passing that filter; diversity is compared only among scaffolds with at least half their length covered.

Pairwise dN/dS between assembled haplotypes, and between the endogenous element and its exogenous counterpart, was computed on codon-threaded protein alignments by the Nei-Gojobori [49] and Li-Wu-Luo [50] methods.

### Subviral and non-canonical element search

Covariance model searches used Infernal 1.1.5 [29] against Rfam 14.10 (4,227 families) [30] at the family-specific gathering threshold with the --rfam and --nohmmonly heuristics, applied to the viral scaffolds, to circular candidates and, for a 34-family subviral subset, to the complete assembly. The gathering threshold is the criterion for the survey of subviral agents; the cripavirus IGR-IRES reported for picorna-like virus 4 falls below the gathering threshold of its own family and was recovered in a targeted search of that junction at an expectation threshold of 1 × 10⁻³, so the two results are not in conflict. Circular or circularly permuted sequences were detected in two ways: an exact terminal direct repeat test, and a mismatch-tolerant test in which the 5′-terminal 120 nt of each contig was aligned against the whole contig and a second, same-orientation match near the 3′ end taken as evidence of permutation. Protein-level searches for deltavirus, ambivirus, mitovirus and narnavirus marker proteins, and for Oblin-1 [31], used TBLASTN against the complete assembly with reference sets retrieved from NCBI protein.

## Data availability

All sequence data analysed here derive from SRA run SRR2213661 (BioProject PRJNA294233, BioSample SAMN04018083), which is publicly available. The *Xenopsylla cheopis* genome assembly used for endogenous-element screening is GCA_049309425.1 (NIAID_Xche_1.0). Viral genome sequences described in this study are to be deposited in GenBank, and accession numbers will be added before publication and are available in Supplementary Material 1. Protein alignments underlying the phylogenetic analyses, AlphaFold structural models with per-residue confidence values, and a supplementary workbook containing per-base coverage tables, functional domain assignments, pairwise identity matrices, structural comparison scores and the accession lists defining every phylogenetic dataset are provided in Supplementary Material 1.

## Supplementary information

### Supplementary figures

**Figure S1.**
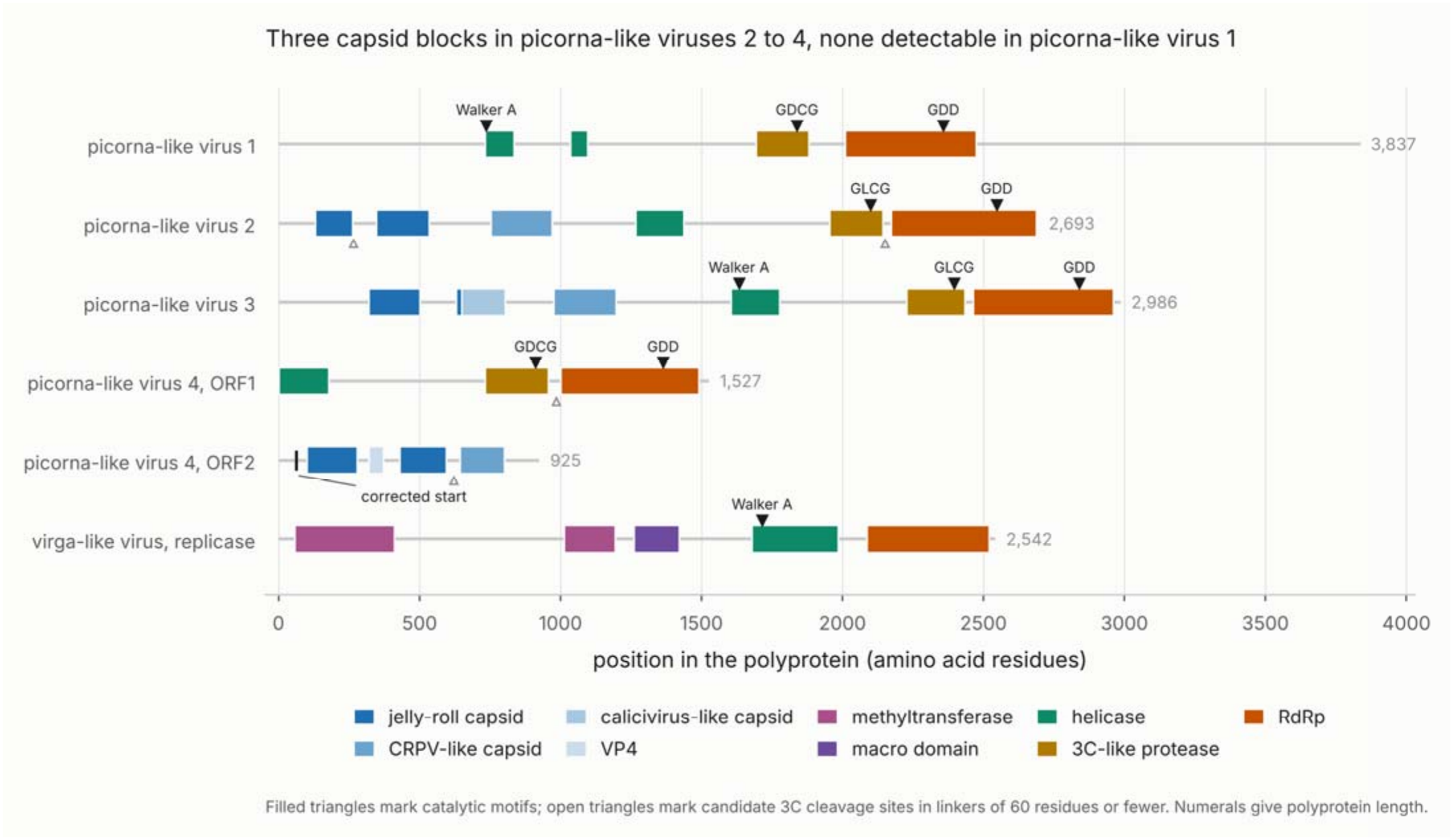
Domain architecture of the picorna-like and virga-like polyproteins, with catalytic residues. Each polyprotein is drawn to a common residue scale with domain blocks coloured by class and the supporting signature database indicated; the capsid classes are resolved here to the individual signature level (jelly-roll, cricket paralysis virus-like, calicivirus-like and VP4), where Figure 2 collapses them to a single capsid class. Positions of the polymerase motif C tripeptide, the superfamily-3 helicase Walker A motif and the GxCG protease nucleophile are marked above each backbone, and candidate 3C cleavage positions below. Picorna-like viruses 2 and 3 carry capsid domains amino-terminal to the replicative module, as in iflaviruses; picorna-like virus 4 separates non-structural and structural polyproteins, as in dicistroviruses, its structural polyprotein carrying three jelly-roll domains and a VP4 domain; and picorna-like virus 1 carries no detectable capsid domain, with its amino-terminal 733 and carboxy-terminal 1,368 residues both unassigned.

**Figure S2.**
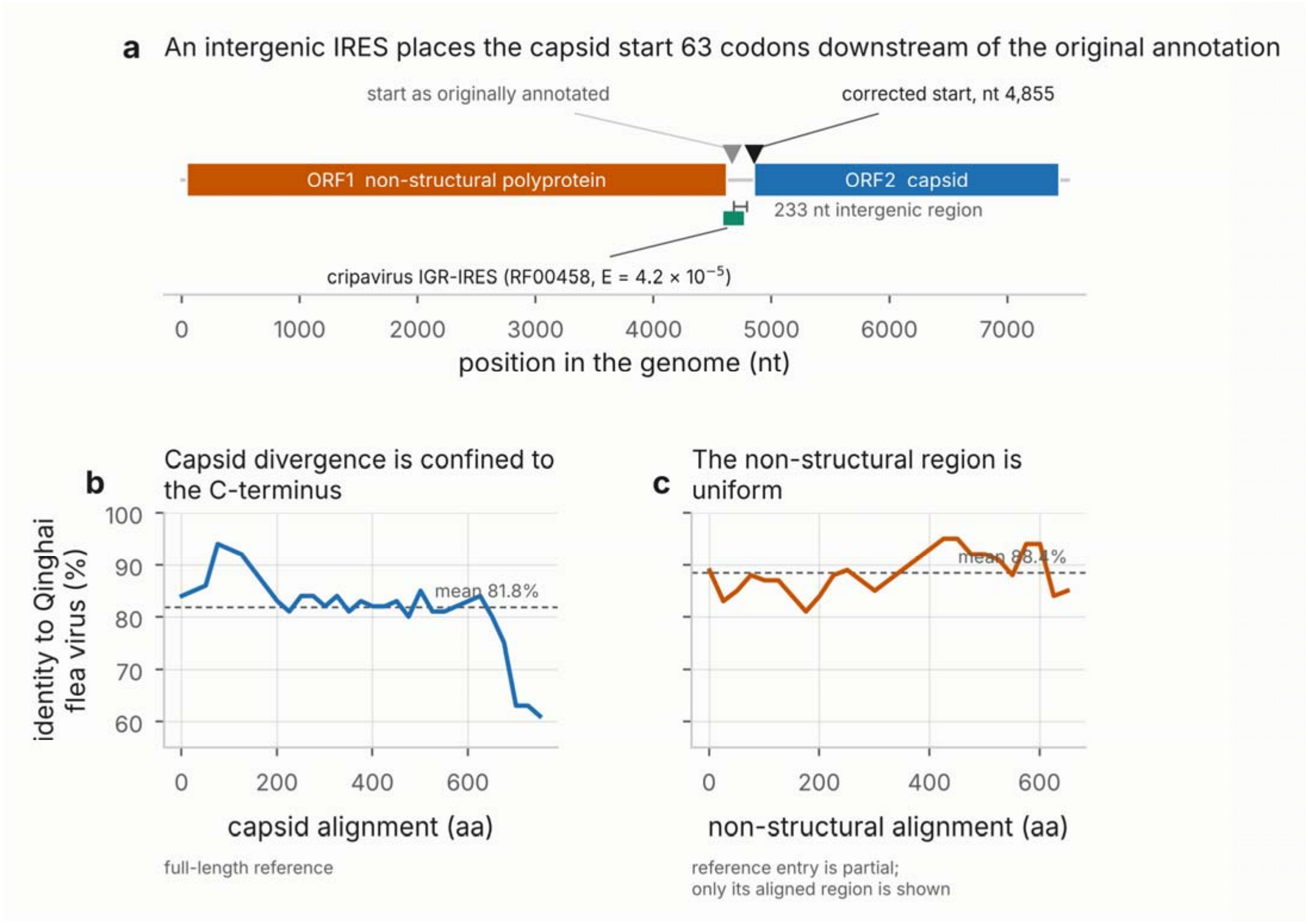
Corrected genome organisation of picorna-like virus 4 across the intergenic region. (**a**) The annotated and corrected initiation codons of the structural polyprotein against the position of the cripavirus intergenic internal ribosome entry site recovered by covariance model search (Rfam RF00458, nt 4,593 to 4,768). The annotated 44 nt intergenic region placed the initiation codon inside the IRES and left an in-frame termination codon eight codons upstream of the recorded start; the corrected AUG at nt 4,855 yields a 233 nt intergenic region containing the complete element and an 862-residue capsid polyprotein matching the length of the Qinghai flea virus capsid. (**b**) Sliding-window amino acid identity to the Qinghai flea virus capsid along the corrected protein, showing divergence confined to the carboxy-terminus. (**c**) The same analysis for the non-structural polyprotein, which is uniform along its length.

**Figure S3.**
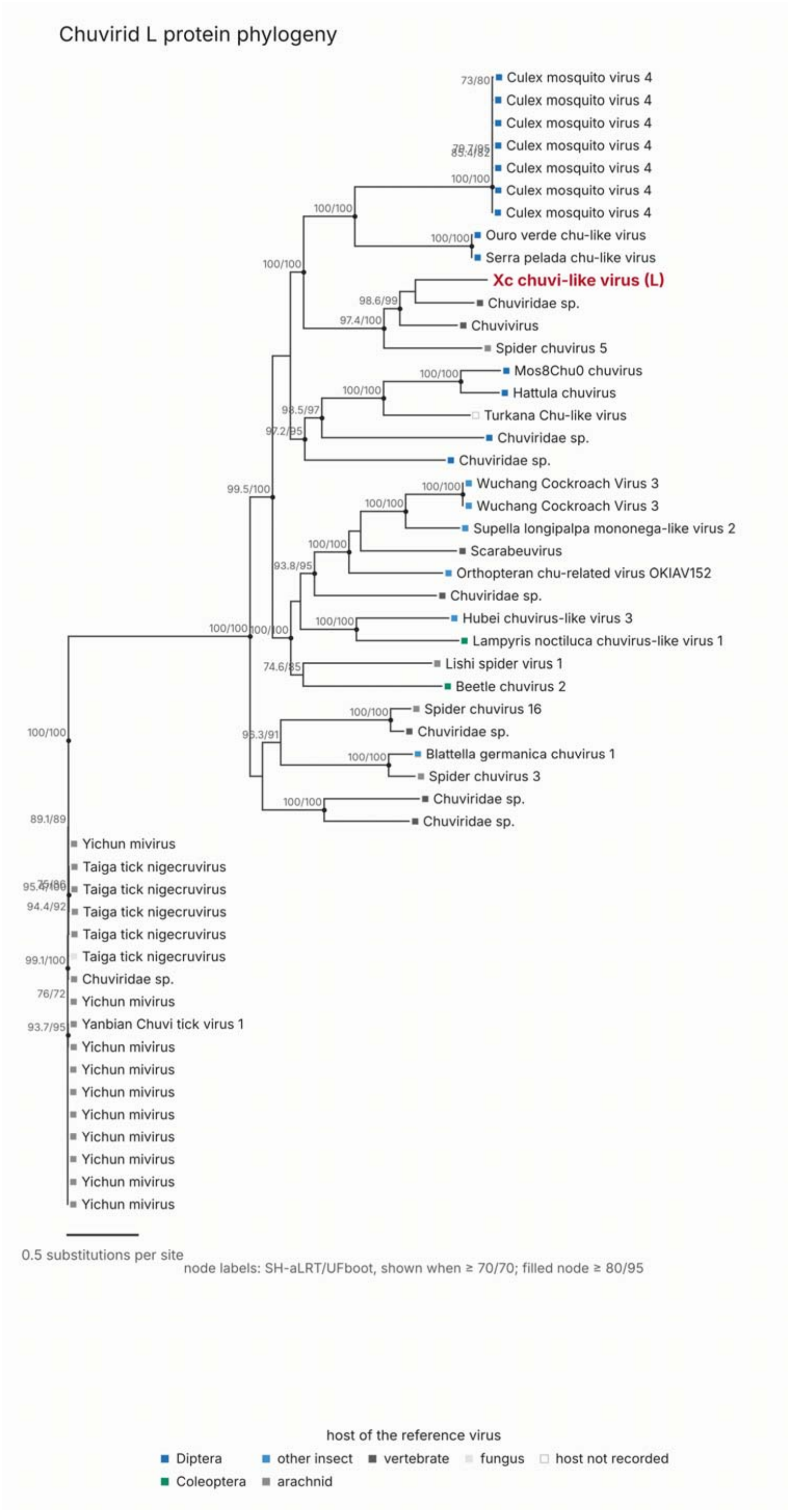
Chuvirid L protein phylogeny. Inference from 51 sequences under Q.pfam+F+I+G4, with filled nodes indicating SH-aLRT ≥ 80 and ultrafast bootstrap ≥ 95, tip labels annotated by resolved host group, and the chuvi-like virus of *X. cheopis* in red. The virus is sister to an unclassified *Chuviridae* sp. at 51.5% L-protein identity, within an arthropod-associated radiation, placing it as a new species inside an established genus-level grouping under the ICTV chuvirid criteria. Bunyavirid L protein phylogeny

**Figure S4.**
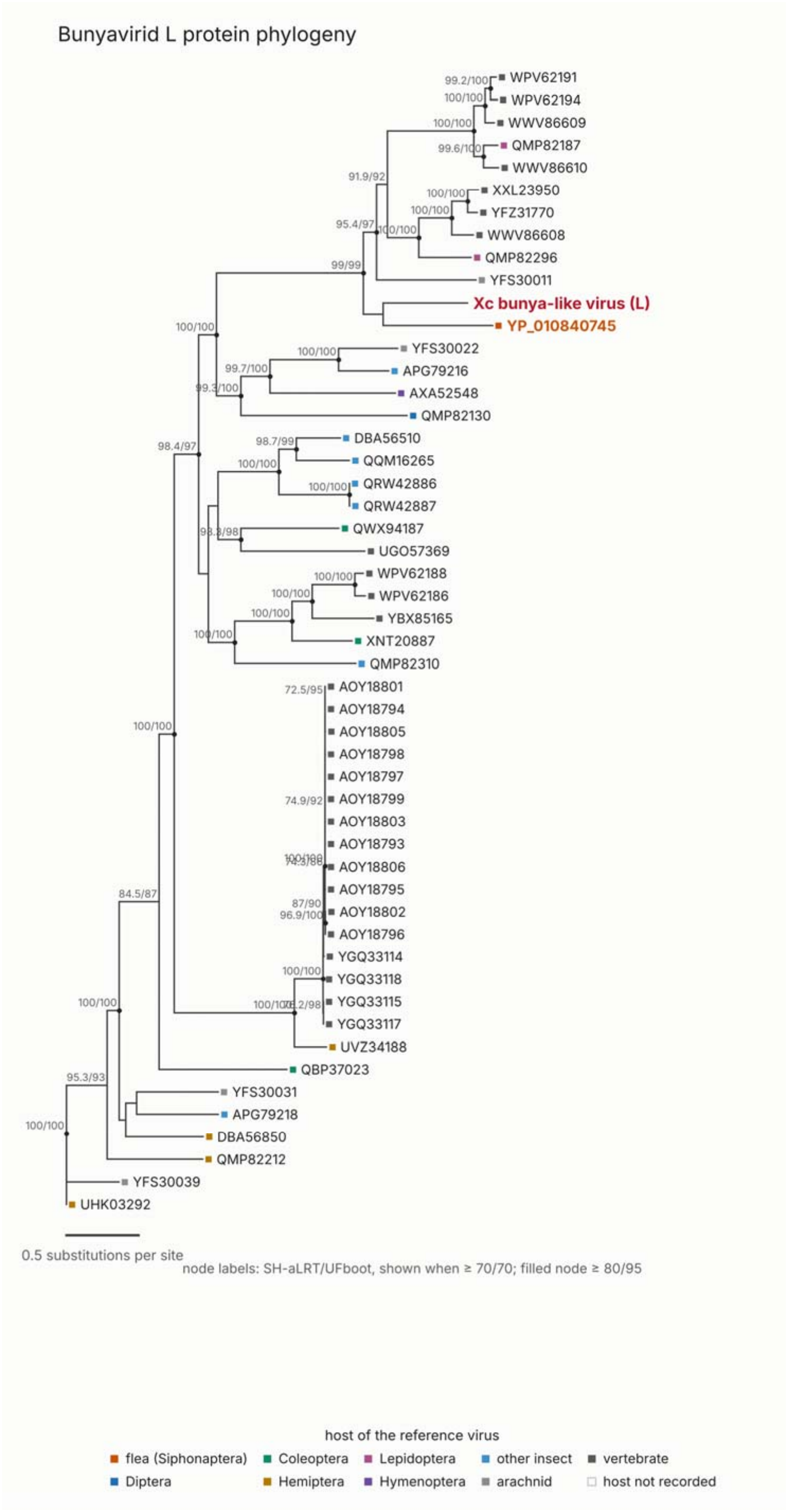
Bunyavirid L protein phylogeny. Inference from 51 sequences under Q.pfam+F+I+G4, annotated as in Figure S3. The bunya-like virus of *X. cheopis* falls closest to Browner virus (43.5% identity) within a clade of invertebrate phenuivirus-related viruses supported at 98.5/99, sister to a group containing *Wuhan insect virus 16* and *Spider bunya-like virus 28*.

**Figure S5.**
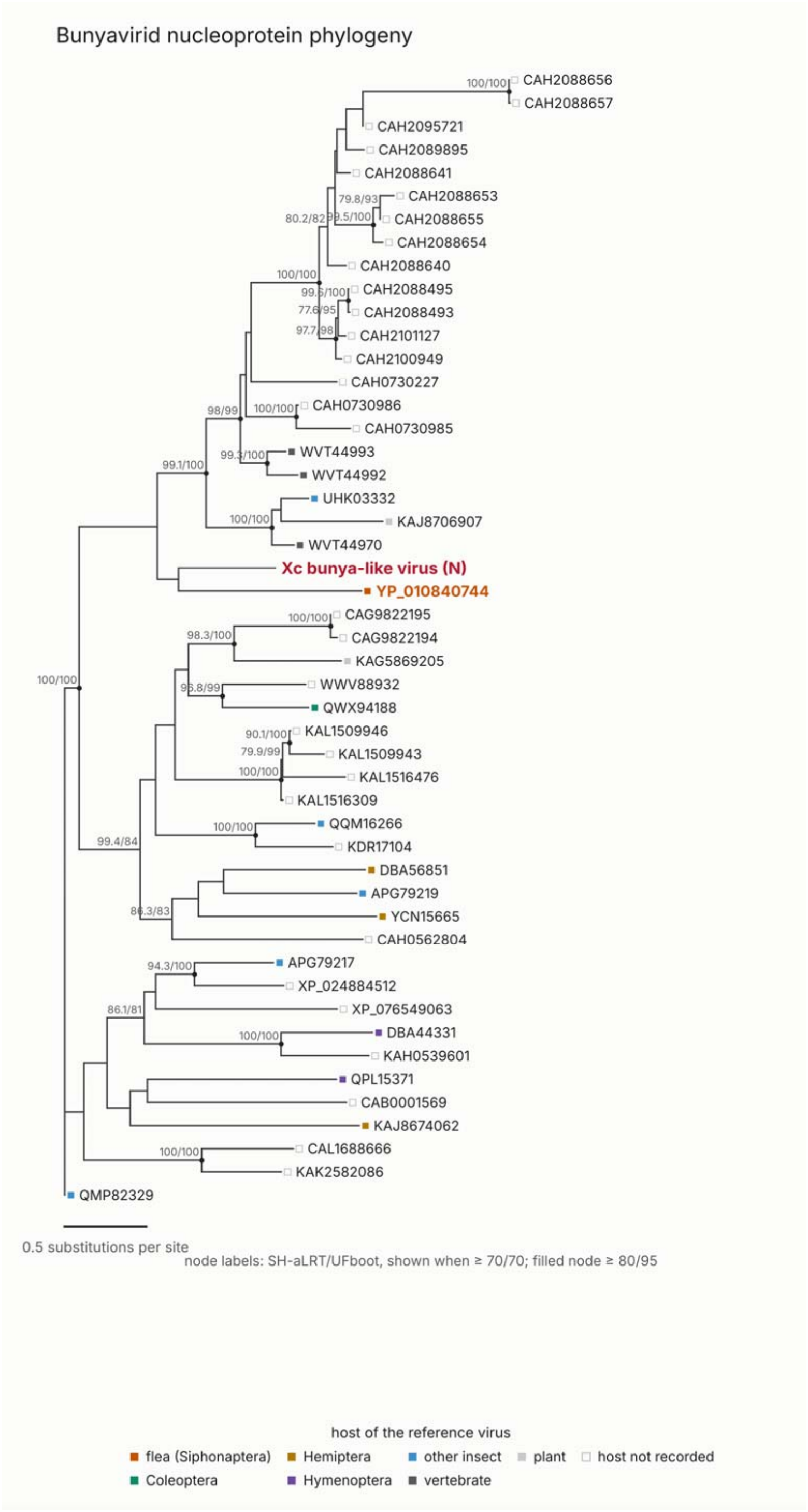
Bunyavirid nucleoprotein phylogeny. Inference annotated as in Figure S3. The bunya-like virus is again closest to Browner virus, at 35.0% identity, congruent with the L phylogeny and establishing that the two separately assembled segments belong to one virus. Several nucleoprotein elements annotated from other insect genome assemblies are present and are marked.

**Figure S6.**
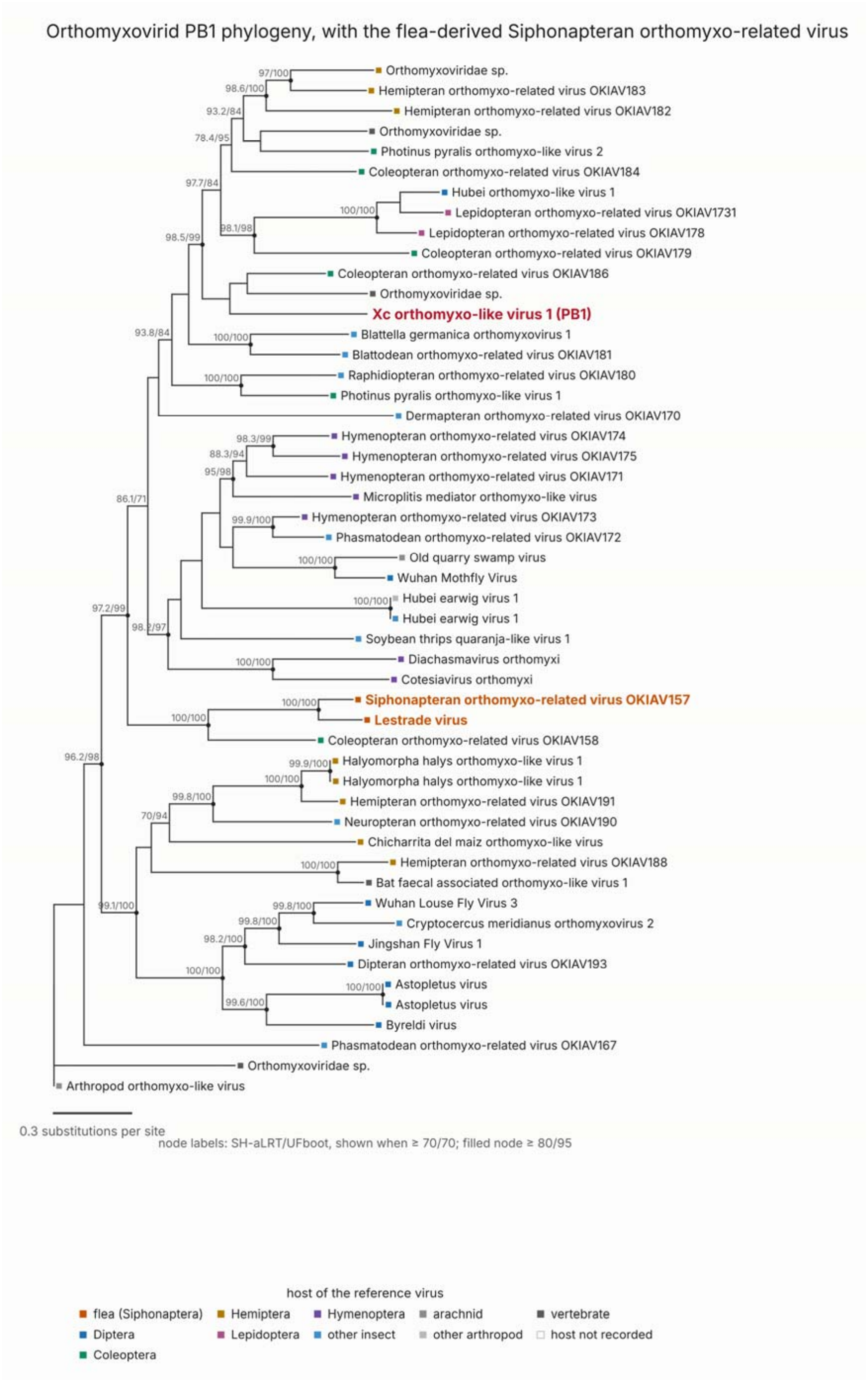
Orthomyxovirid PB1 phylogeny. Inference from 51 sequences, annotated as in Figure S3. Orthomyxo-like virus 1 groups with insect orthomyxo-related viruses, closest to *Coleopteran orthomyxo-related virus OKIAV186* at 59.2% identity within a clade supported at 98.5/99, distant from the influenza viruses.

**Figure S7.**
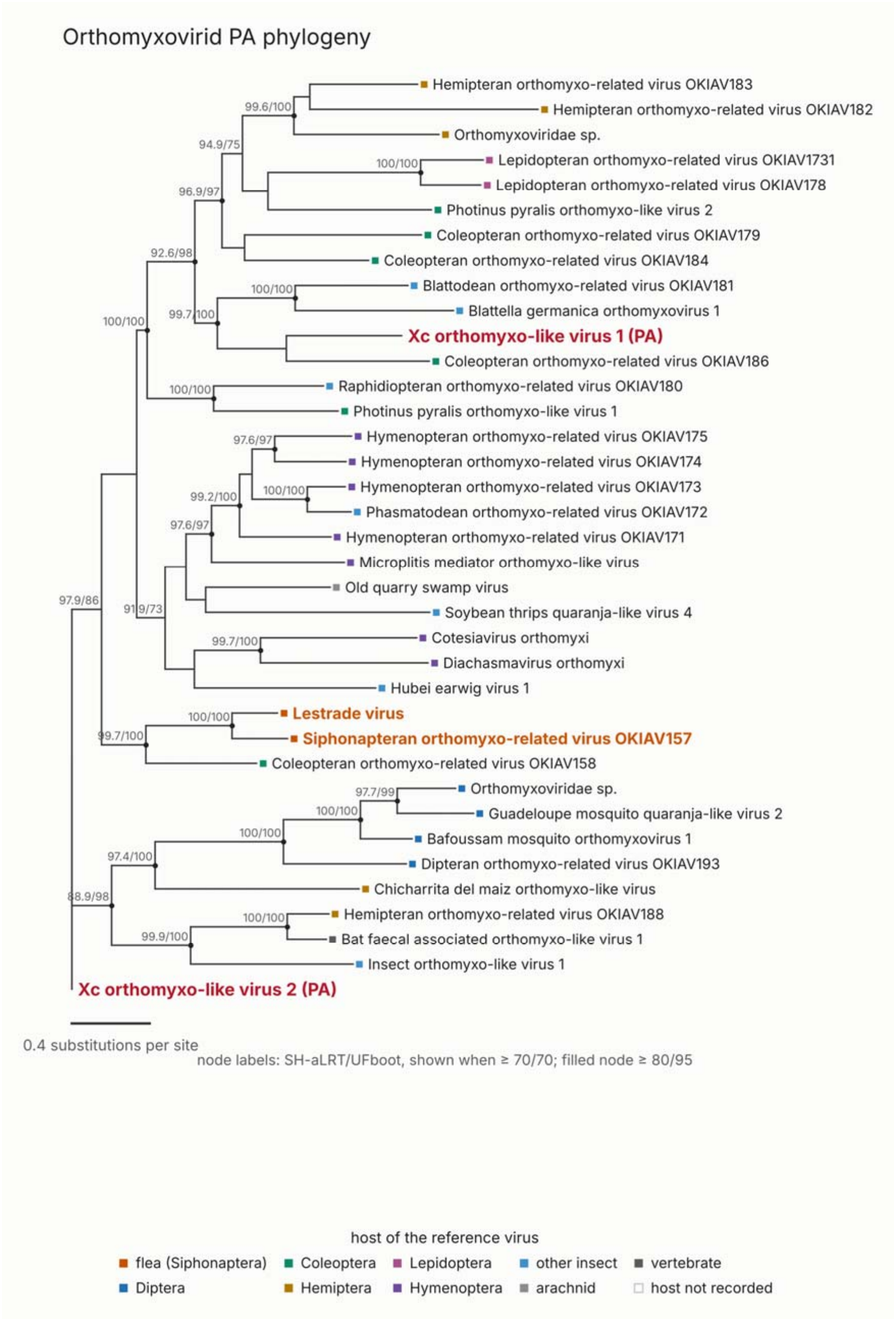
Orthomyxovirid PA phylogeny. Inference annotated as in Figure S3. Orthomyxo-like virus 1 is placed congruently with its PB1, beside *Coleopteran orthomyxo-related virus OKIAV186* at 46.1% identity. Orthomyxo-like virus 2, represented by a 143-residue fragment retained after relaxing the coverage filter, falls within a clade supported at 97.9/86 that also contains Lestrade virus of Australian *Pygiopsylla* fleas and *Siphonapteran orthomyxo-related virus OKIAV157* of the European hen flea *Ceratophyllus gallinae*, the two being sister to each other at 100/100. Its own subtending group, supported at 68.5/82, comprises dipteran and hemipteran orthomyxo-like viruses, so it shares a clade with the flea viruses without being their immediate neighbour. This tree is inferred from the relaxed-coverage alignment, which is the only one of the two PA datasets that retains the fragment.

**Figure S8.**
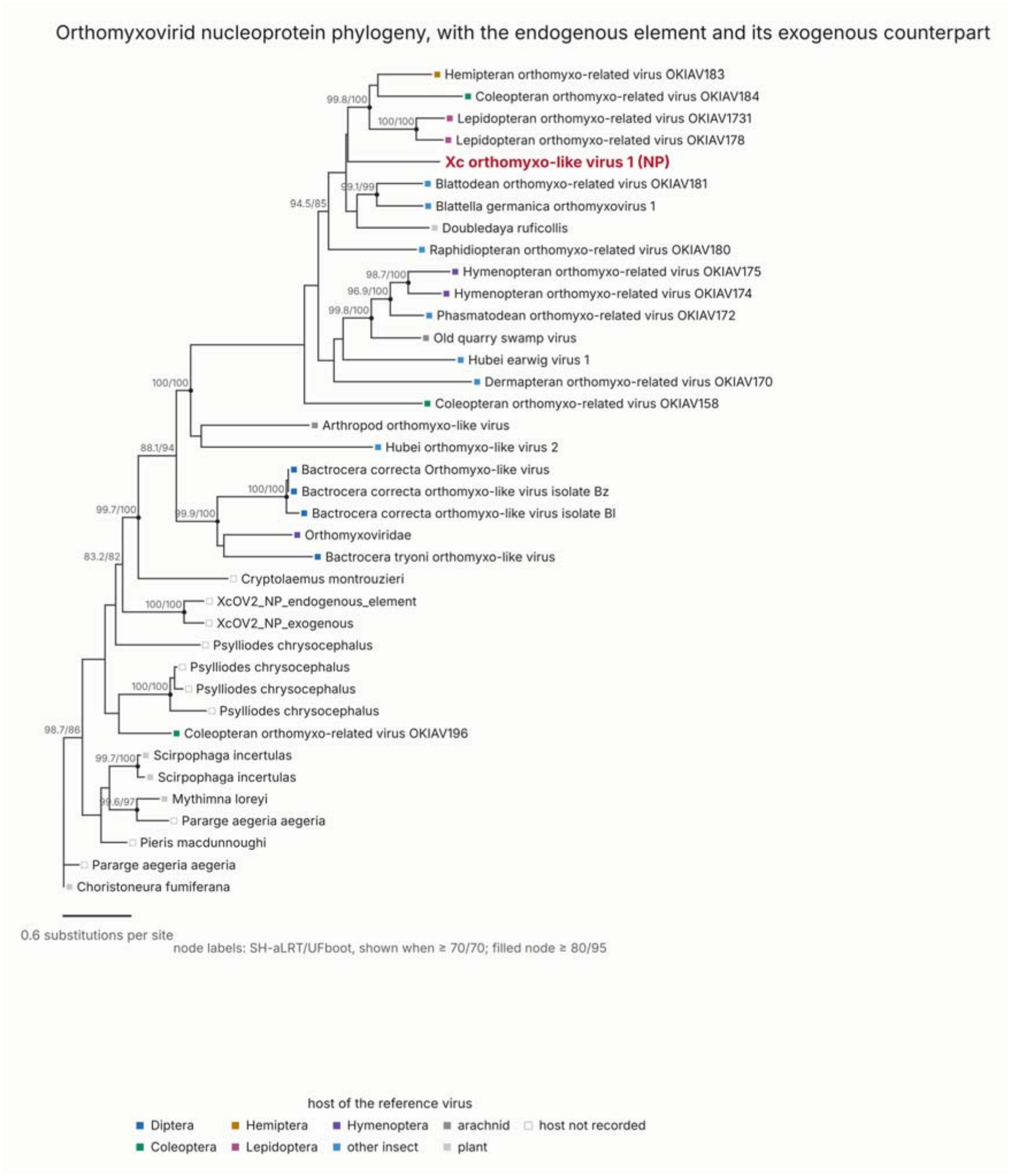
Orthomyxovirid nucleoprotein phylogeny separating the endogenous element from the exogenous viruses. Inference annotated as in Figure S3, with grey squares marking sequences annotated from host genome assemblies rather than from virus isolates. The tree separates into exogenous insect orthomyxo-like viruses, containing orthomyxo-like virus 1 and the exogenous nucleoprotein of orthomyxo-like virus 2 recovered by reassembly, and a clade of endogenous genomic elements supported at 86.6/80, containing the *X. cheopis* element alongside copies from two chrysomelid beetles, a coccinellid and four lepidopterans. The branch subtending orthomyxo-like virus 1 carries 0.4/77, so this marker does not place that virus.

**Figure S9.**
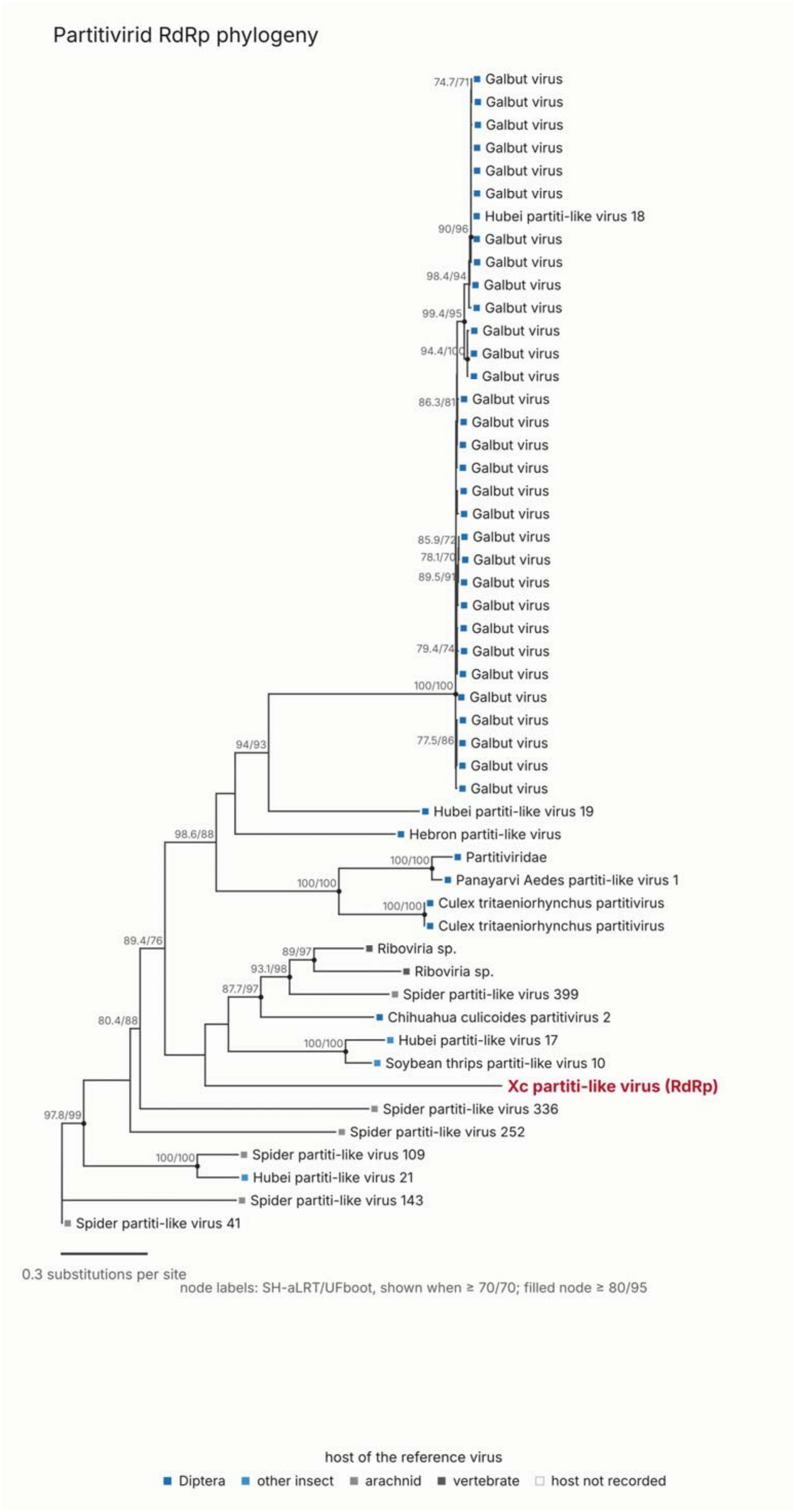
Partitivirid RdRp phylogeny. Inference annotated as in Figure S3. The partiti-like virus falls within the arthropod partitivirus radiation, in a clade supported at 89.4/76 containing *Galbut virus* at 54.8 to 55.5% identity, with *Chihuahua culicoides partitivirus 2* and *Hubei partiti-like virus 17* as nearest neighbours.

**Figure S10.**
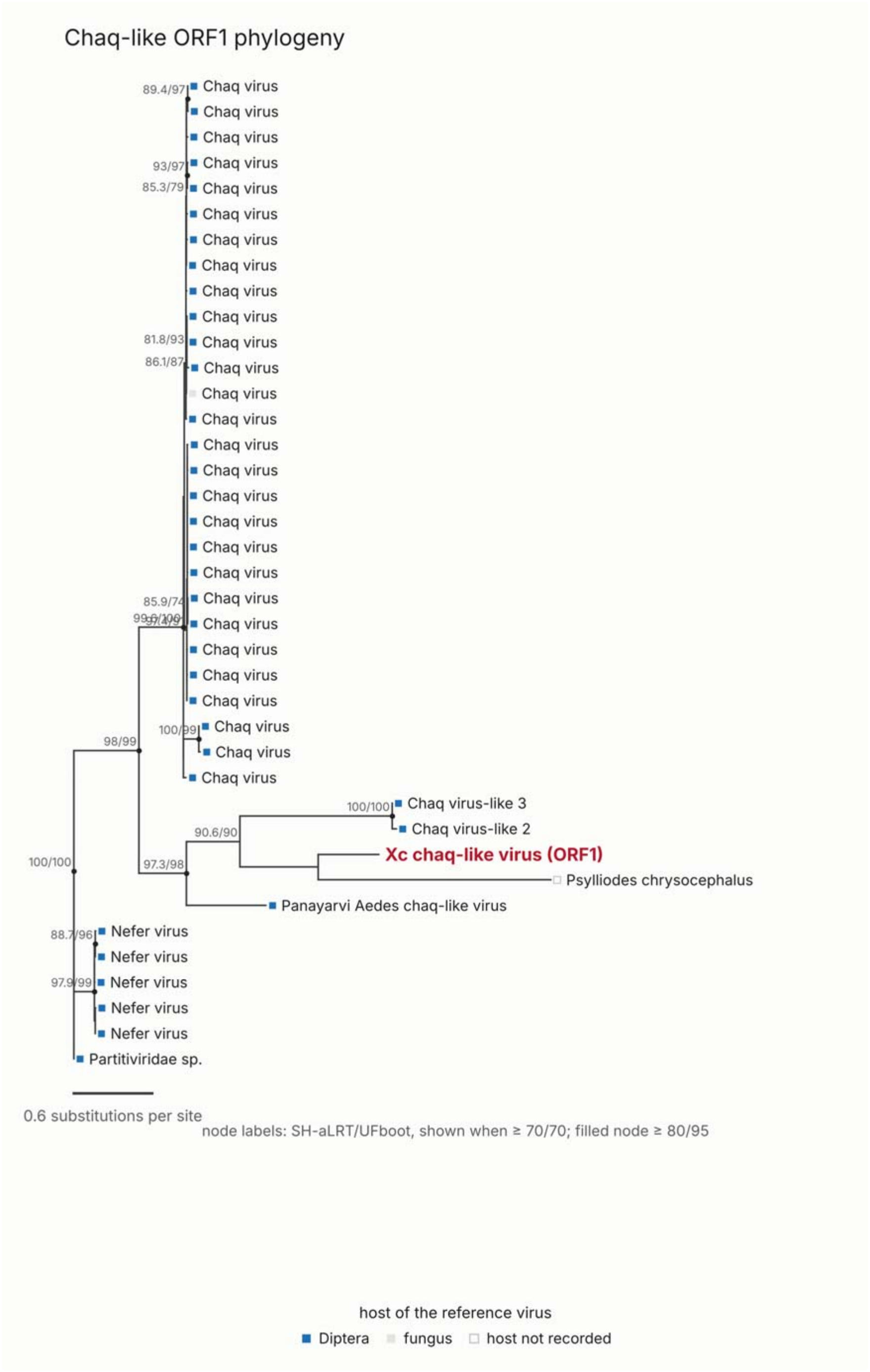
Chaq-like ORF1 phylogeny. Inference annotated as in Figure S3. The chaq-like RNA of *X. cheopis* groups with *Chaq virus-like 2* and *3* at 90.6/90 and with *Panayarvi Aedes chaq-like virus* at 97.3/98, ahead of *Drosophila* chaq virus. Its nearest relative in the tree is a sequence annotated from the genome of the flea beetle *Psylliodes chrysocephalus* at 27.2% identity, indicating that chaq-like sequences are themselves subject to endogenisation.

**Figure S11.**
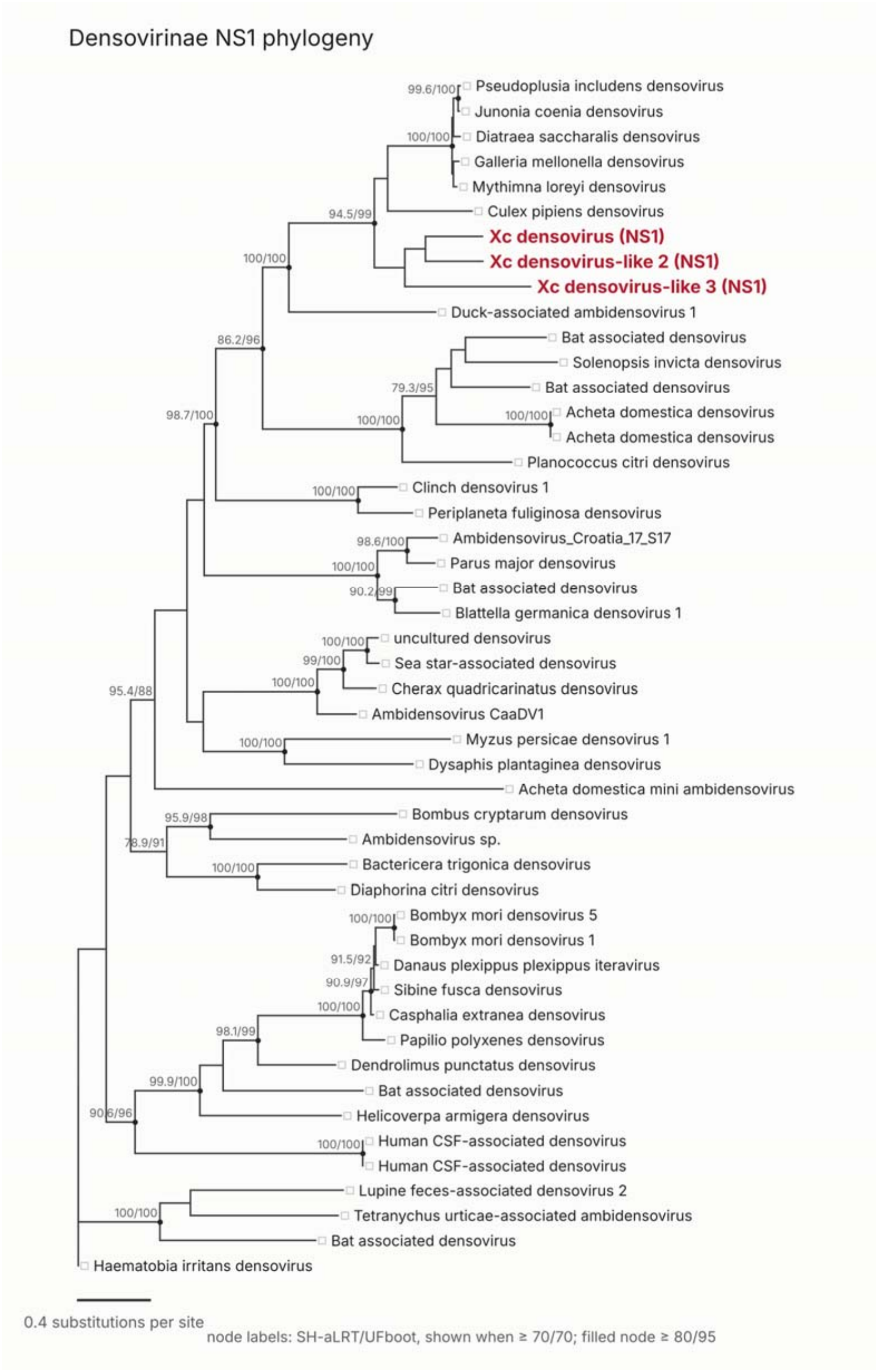
Densovirus NS1 phylogeny. Inference annotated as in Figure S3. The NS1 recovered by reassembly falls within the *Densovirinae*, 50.5% identical to *Mythimna loreyi densovirus* NS1. Two further NS1-bearing contigs recovered by reassembly are shown; they group with this sequence rather than falling in separate positions, so the tree does not by itself establish them as distinct lineages, and that reading rests on their pairwise divergence instead.

**Figure S12.**
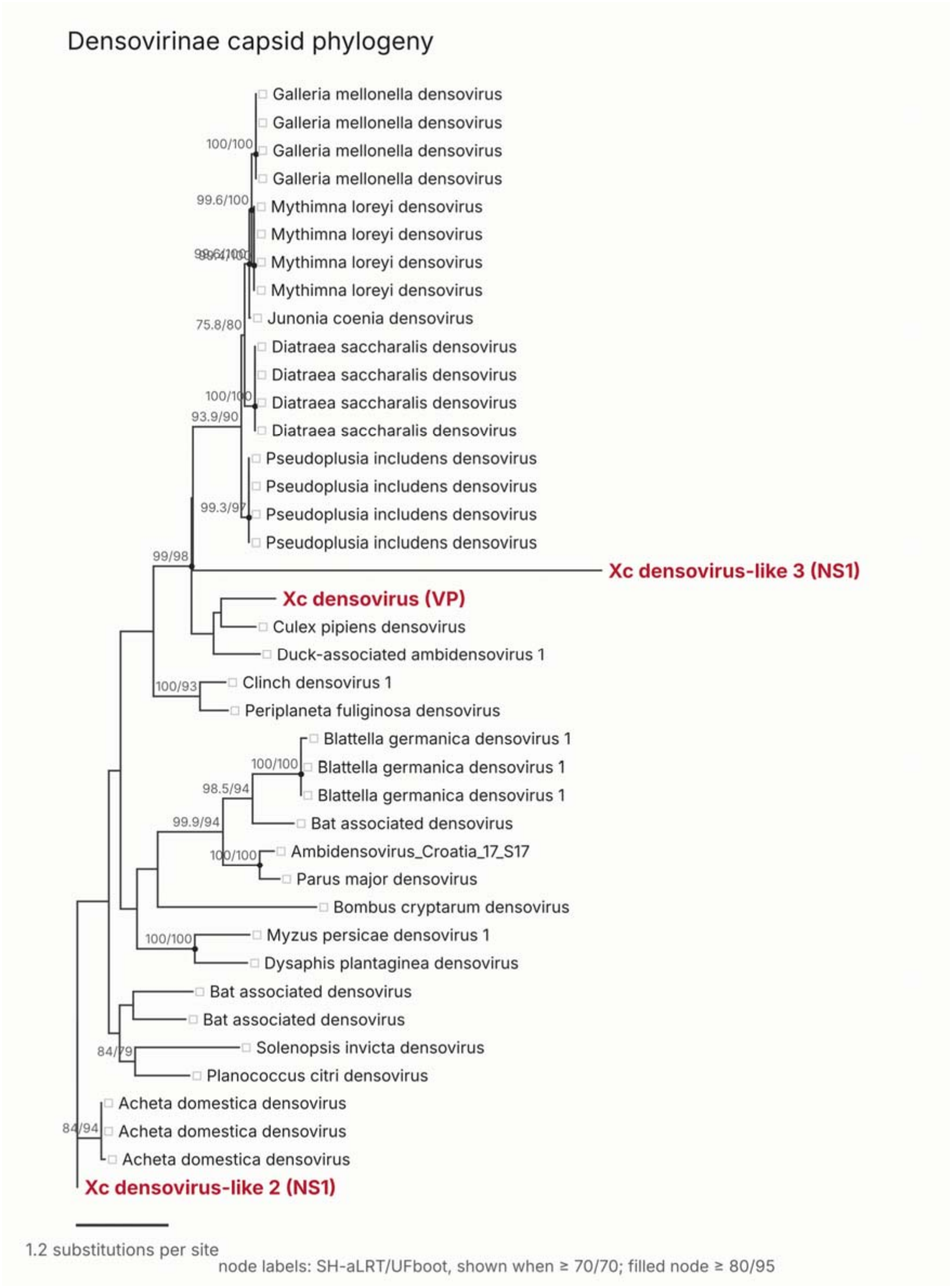
Densovirus capsid phylogeny. Inference annotated as in Figure S3. The 596-residue capsid protein is 43.0% identical to *Culex pipiens densovirus* VP1 and groups within the mosquito and lepidopteran densoviruses.

**Figure S13.**
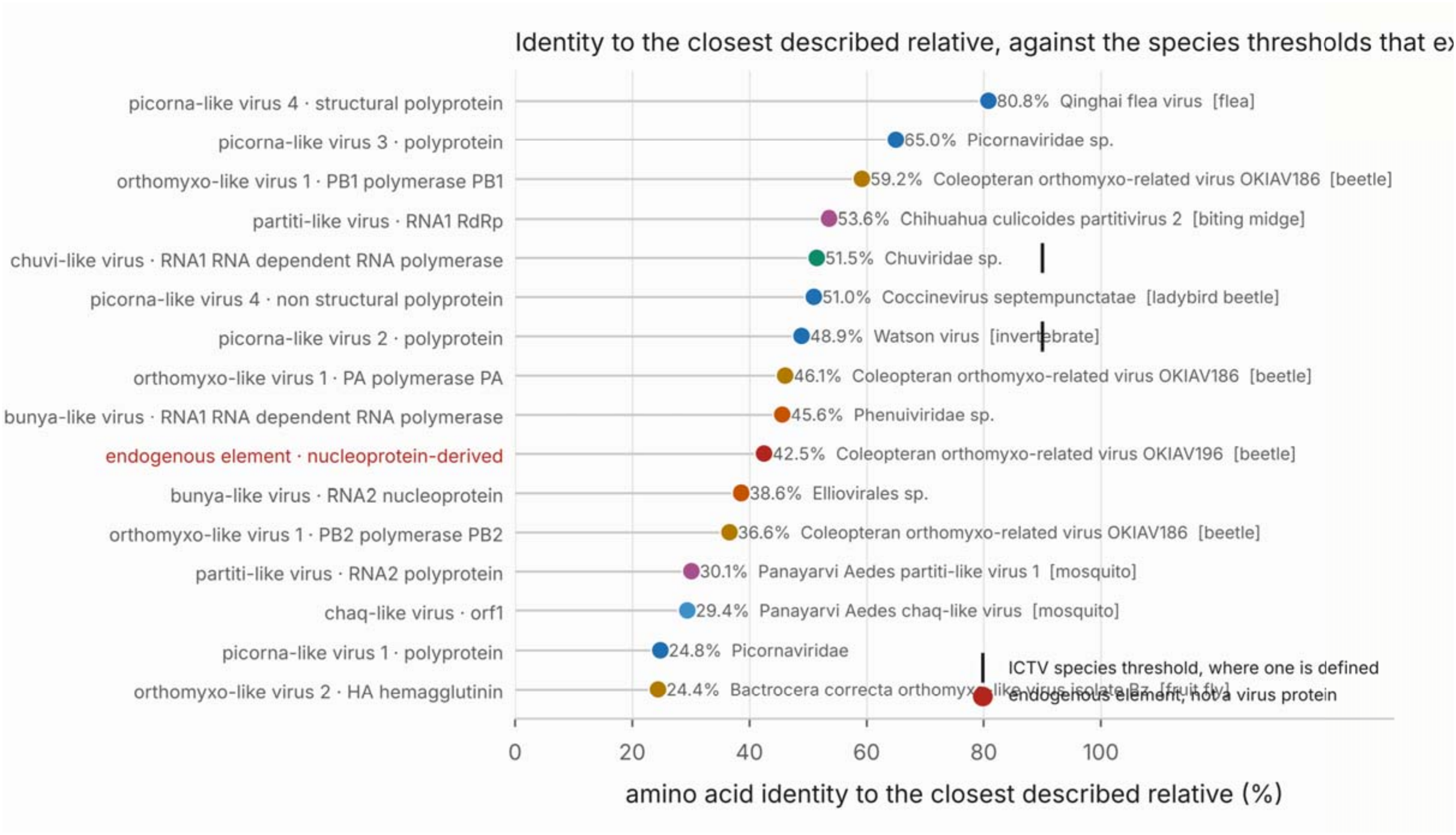
Identity to the closest described relative for each diagnostic protein. Amino acid identity of each protein to its closest database relative, with the host group of that relative given beside each point. A vertical mark denotes the ICTV species threshold where one is defined, which among the families represented here is the case only for the chuvirid L protein and the iflavirid capsid; no threshold is drawn for the remaining lineages, for which ICTV has established none. The sequence previously assigned as the nucleoprotein segment of orthomyxo-like virus 2 is shown in red and labelled as the endogenous element, since it is a transcribed locus of the flea genome and not a virus protein; its 42.5% match to a coleopteran orthomyxo-related virus is a property of the element and not of any virus described here.

**Figure S14.**
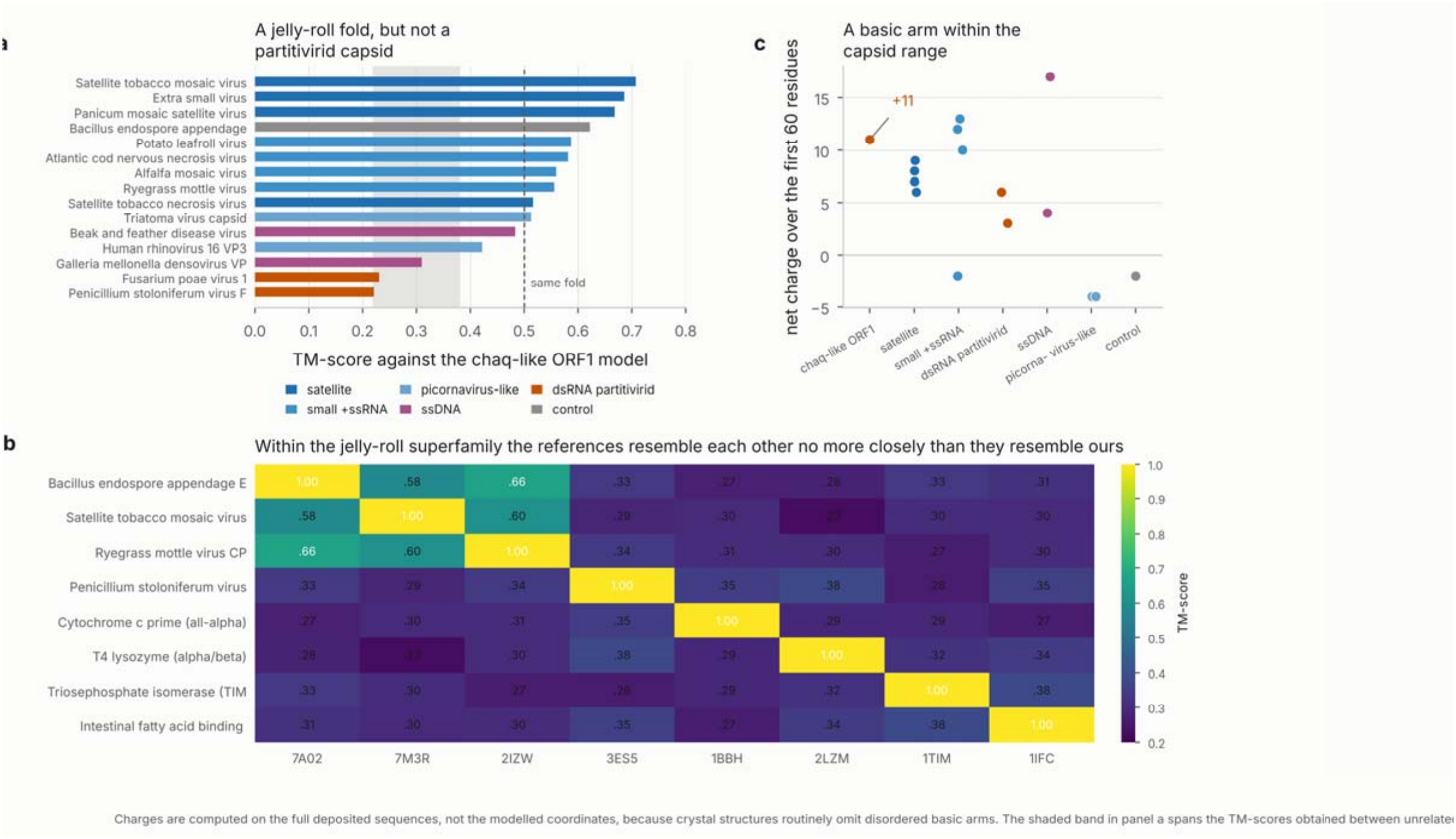
Structural evidence bearing on the chaq-like ORF1 product. (**a**) TM-scores of the chaq-like ORF1 model against the capsid reference panel, ordered by score, with the fold-negative floor of 0.22 to 0.38 shaded. The two partitivirid capsid structures fall at the floor, so the protein does not share the partitivirid capsid fold. (**b**) All-against-all TM-score matrix of the reference panel itself, showing that within the jelly-roll superfamily the references resemble one another no more closely than they resemble this protein, so the score cannot distinguish a satellite capsid from the capsid of an autonomous small RNA virus. (**c**) Net charge over the first 60 residues for satellite capsids, small positive-sense RNA virus capsids and partitivirid capsids, computed on full deposited sequences rather than on modelled coordinates, with the chaq-like protein marked. Its value of +11 sits inside the capsid range rather than above it.

**Figure S15.**
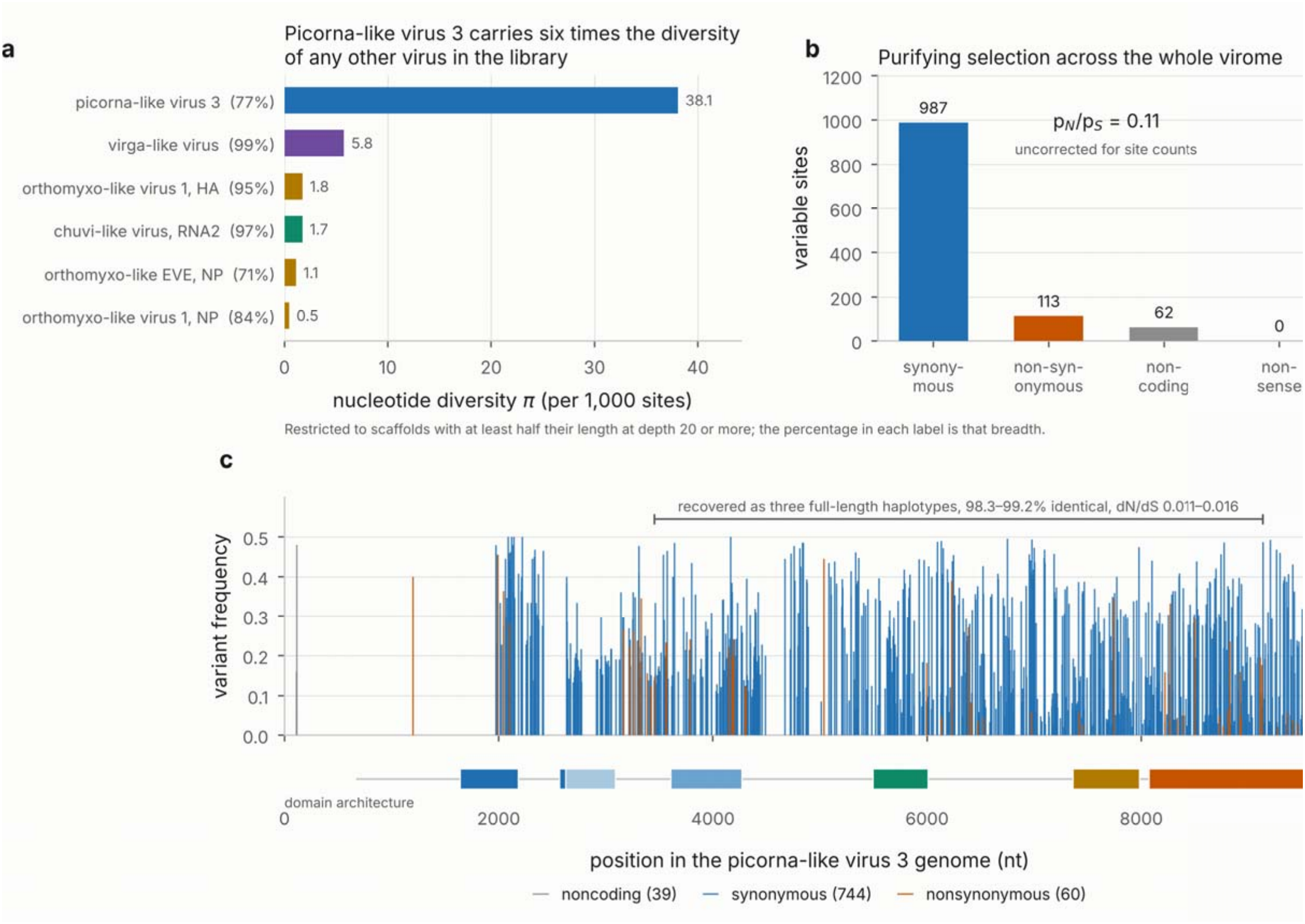
Intra-host variation across the virome. (**a**) Nucleotide diversity π per scaffold among the scaffolds with at least half their length covered at 20-fold, with the breadth achieved given beside each; picorna-like virus 3 is the outlier at π = 0.038, six times the next highest value. (**b**) Counts of synonymous, non-synonymous and non-coding variants per scaffold at positions covered at least 20-fold with a minimum variant frequency of 0.02. No nonsense variant occurs anywhere in the virome, and the uncorrected ratio of non-synonymous to synonymous sites is 0.11. (**c**) Variant frequency along the picorna-like virus 3 genome, with the block resolved into three co-circulating haplotypes marked.

**Figure S16.**
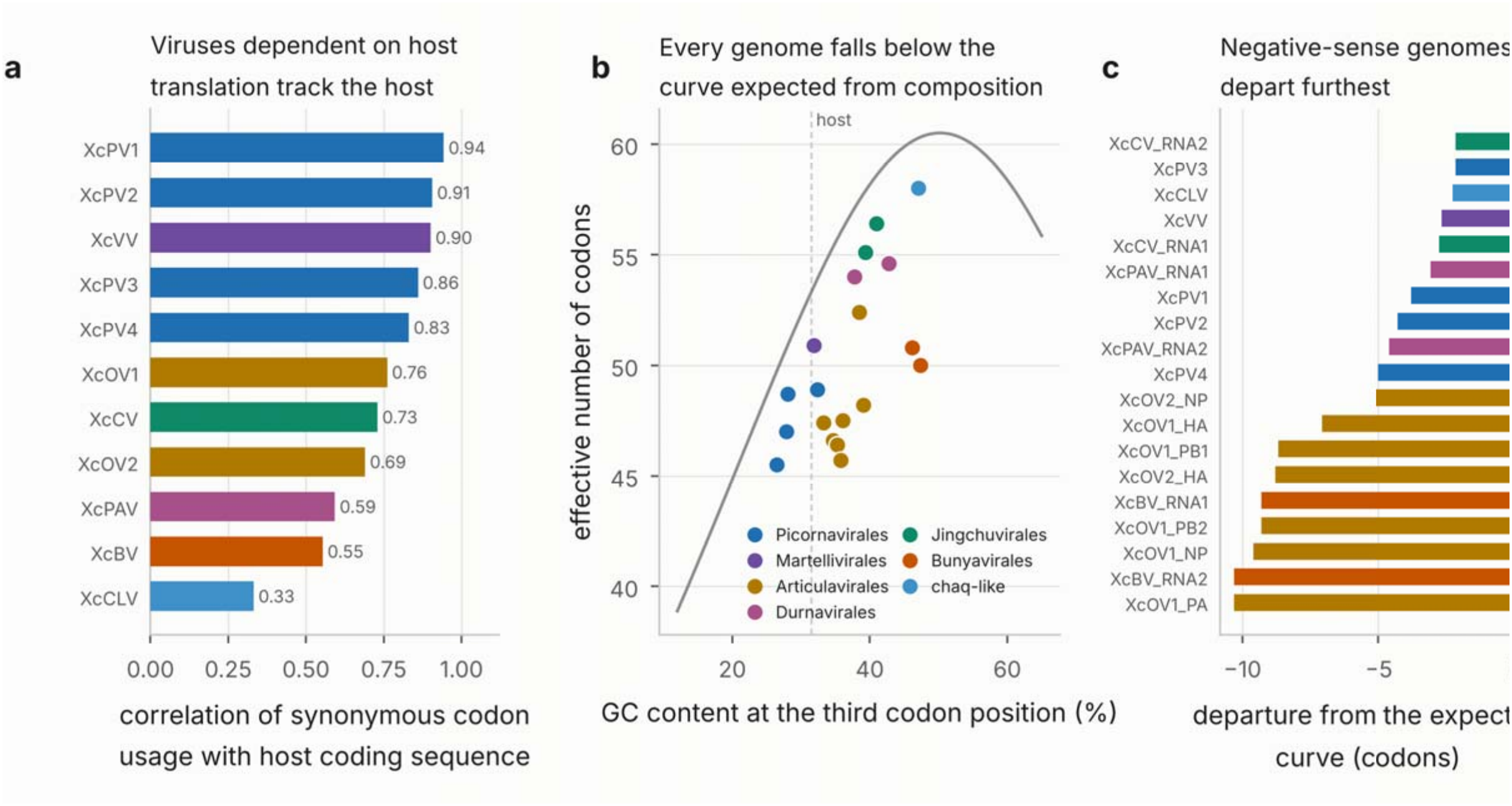
Codon usage of each virus against conspecific host coding sequence. (**a**) Pearson correlation of relative synonymous codon usage with 68,000 codons from 384 *X. cheopis* coding sequences. The four picorna-like viruses and the virga-like virus, which depend wholly on host translation, reach 0.83 to 0.94; the segmented negative-sense and double-stranded viruses reach 0.55 to 0.76; the chaq-like RNA is the outlier at 0.33. (**b**) Effective number of codons against third-position GC content, with Wright’s expectation under mutational bias alone drawn and the host value marked. Every genome falls below the curve, so codon use is more constrained than base composition alone requires. (**c**) Departure from that expectation per genome; the segmented negative-sense genomes depart furthest.

**Figure S17.**
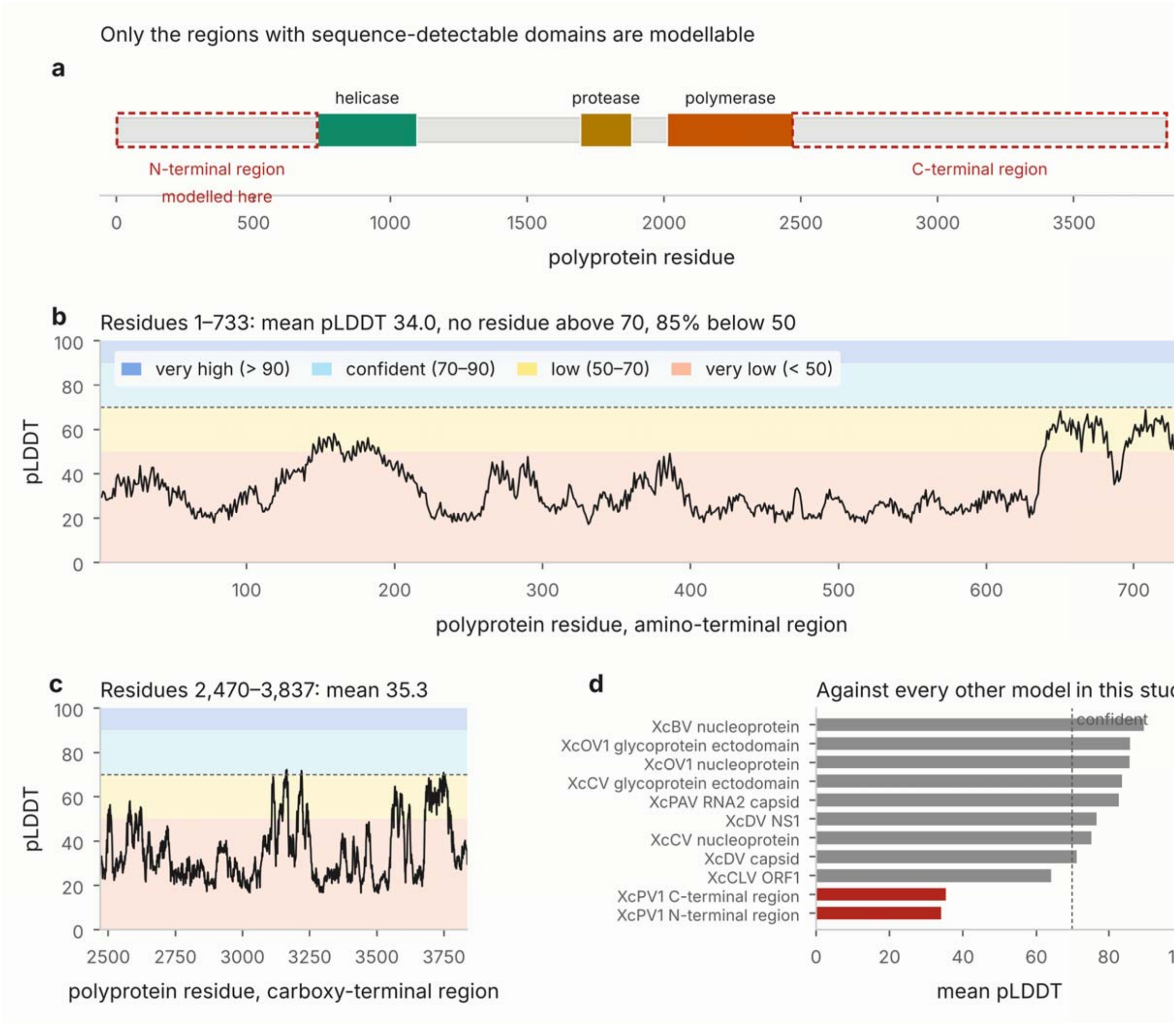
Neither unassigned region of the picorna-like virus 1 polyprotein returns an interpretable model. (**a**) The 3,837-residue polyprotein with its three sequence-detectable domains, and the two regions carrying no domain assignment outlined. (**b**) Per-residue model confidence across the amino-terminal 733 residues, the position occupied by the capsid proteins in picorna-like viruses 2 and 3, with the AlphaFold confidence bands shaded. Mean pLDDT over Cα atoms is 36.4, one residue reaches 70.6 and none exceeds it, and 82% fall below 50. (**c**) The same profile for the carboxy-terminal region, residues 2,470 to 3,837, mean pLDDT 38.1. (**d**) Mean pLDDT of both regions against every other model in the set, none of which falls below 64 on the same Cα basis. Source data in Tables S31 and S49.

**Supplementary tables.** Supplementary Tables S1 to S52 are provided as a single workbook with one sheet per table and a contents sheet listing each table, its dimensions and the analysis that produced it. The workbook covers the virus inventory and coding coordinates (S1, S2), coverage and abundance (S3 to S6), codon and compositional analyses (S7 to S9), similarity searches and protein annotation (S10 to S19), phylogenetic datasets and host annotation of references (S20 to S22), structural models and fold comparisons (S23 to S32), intra-host variation (S33 to S37), endogenous element screening (S38, S39), the subviral element survey and nucleotide-level analyses (S40 to S46), the reassembly screen (S47, S48), the confidence profile of the picorna-like virus 1 amino-terminal region (S49), the secondary-structure content of each model over its confident core (S50), the TM-scores under both normalisations (S51), and the nucleotide screen of every scaffold against the host genome (S52).

## Author contributions and declarations

Conceptualization, N.B and H.D; data analysis, N.B, and H.D; writing, original draft preparation, N.B and H.D.; writing, review and editing, N.B and H.D. All authors have read and agreed to the published version of the manuscript.

## Declaration of AI-assisted technologies

During the preparation of this work, the authors used Claude Opus 5.5 (Anthropic) to assist with analysis of public sequence data, figure preparation, and editing of the text. The authors reviewed and edited the output as needed and take full responsibility for the content of the published article.

