## Supplementary Material 1 for "Insights into the virome of the oriental rat flea *Xenopsylla cheopis*, the primary vector of the plague agent *Yersinia pestis*": README.txt

Supplementary data for: the RNA and DNA virome of the oriental rat flea
Xenopsylla cheopis reconstructed from public sequence data (SRA run SRR2213661)

CONTENTS

tables/
  Supplementary_Tables_Xcheopis_virome.xlsx
      53 sheets. Contents sheet lists every table. Includes the virus master
      table, CDS coordinates, per-scaffold and per-virus coverage, nucleotide
      and codon composition, RdRp motif assignments, BLAST results against nr
      and viral RefSeq, pairwise identity matrices, functional domain blocks,
      TM-score panels under both normalisations, host-genome BLASTN of the
      candidate endogenous element, confident-core secondary structure, and
      the accession lists defining every phylogenetic dataset (S12).

structures/
  Sixteen AlphaFold models in mmCIF format, with per-residue pLDDT in the
  B-factor field, plus the full-data and summary-confidence JSON files for
  the XcPV1 C-terminal model. Monomers, and the dimeric, trimeric and
  pentameric assemblies used for the capsid and glycoprotein comparisons.

alignments/
  Protein alignments underlying the maximum-likelihood phylogenies, each as
  the unaligned input (*_unaligned.faa) and the gap-trimmed alignment used
  for inference (*_trimmed.faa). Nine datasets: chaq, chuvi_L, denso_NS1,
  denso_VP, orthomyxo_PA, orthomyxo_PA_full, orthomyxo_PB1, partiti_rdrp,
  picornavirales_rdrp. The bunya_L, bunya_N and orthomyxo_NP datasets are
  not included here; their reference composition is defined by the accession
  lists in sheet S12 of the supplementary workbook.

sequences/
  xeno_nt.fna       virus genome and segment sequences, nucleotide
  xeno_proteins.faa predicted proteins

Maximum-likelihood tree files and the analysis scripts are available from
the corresponding author on request.
